# The APC/C activators SlCCS52A1 and SlCCS52A2 regulate cell divisions during plant and fruit development via different mechanisms

**DOI:** 10.64898/2026.12.14.773797

**Authors:** Jean-Philippe Mauxion, Norbert Bollier, Christian Chevalier, Nathalie Gonzalez

**Affiliations:** Université Bordeaux, INRAE, UMR1332 Biologie du Fruit et Pathologie, F-33140 Villenave d’Ornon, France

## Abstract

The Anaphase Promoting Complex/Cyclosome (APC/C) is an E3 ubiquitin ligase that controls key steps for cell cycle progression via the 26S proteasome-mediated degradation of important cell cycle effectors. The specific recognition of proteins marked for proteolysis is ensured by different activating subunits. In plants, among such APC/C activators are CELL CYCLE SWITCH 52 (CCS52) proteins. In the model plant Arabidopsis, two types of CCS52 proteins (CCS52A and CCS52B) declined into three isoforms (CCS52A1 and CCS52A2, and CCS52B) coexist. While CCS52B seems specifically involved in the progression throughout mitosis, CCS52A1 and CCS52A2 repress cell divisions in a tissue-specific manner. In the present study, we report the existence of a second CCS52A isoform in tomato, namely SlCCS52A2, and perform a comparative functional characterization of the two *CCS52A* genes in tomato. Both SlCCS52A1 and SlCCS52A2 acts as cell division inhibitors during fruit development, according to different mechanisms. SlCCS52A1 is not only essential for the endoreduplication-driven fruit growth, but it also contributes to the maintenance of a low cell division activity within the mesocarp tissue and ensures that endoreduplicated cells remain in a non-proliferative status. SlCCS52A2 is involved in meristem maintenance to preserve the structural and cellular organization of both the QC and the stem cell niche, required for plant architecture and development.

## Introduction

The fruit organ is a unique feature of flowering plants, which originates from a mature ovary and ensures the proper development of seeds prior to their dispersal once they have matured.

In tomato (*Solanum lycopersicum*), the differentiation of the ovary wall gives rise to a fleshy tissue, named the pericarp, which is composed of an ordered pattern of cell layers (Bourdon et al. 2011; Renaudin et al. 2017). Fruit growth in tomato proceeds first by an intense period of cell divisions co-existing with moderate cell expansion within the pericarp, for 7-20 days post anthesis (DPA) according to genotype and environment (Xiao et al. 2009; Pabón-Mora and Litt, 2011; Renaudin et al. 2017). During this period, anticlinal cell divisions increase the cell number in a given layer thus supporting radial growth, while periclinal divisions support the medio-lateral growth thus increasing fruit volume (Renaudin et al. 2017). Thereafter, cell expansion contributes mainly to fruit growth (Joubès et al. 1999; Cheniclet et al. 2005). Remarkably, cell expansion in pericarp cells is concomitant to nuclear endopolyploidy, according to the process of endoreduplication acting as a morphogenetic factor driving rapid fruit growth (Bourdon et al. 2012; Tourdot et al. 2023).

Endoreduplication results from the capacity of cells to modify their classical cell cycle into a partial cell cycle, named the endocycle, where iterative S phases leading to successive rounds of DNA replication occur in the absence of mitosis (Edgar et al. 2014). As to bypass mitosis and commit to endoreduplication, the activity of the mitotic CYCLIN-DEPENDENT KINASE/CYCLIN (CDK/CYC) complexes, which form pivotal enzymatic complexes required for proper phase transitions during the cell cycle, needs to be lowered to below the threshold level that is required for entry into mitosis (De Veylder et al. 2011). Typically, the mitotic CDK/CYC activity, represented by the canonical CDKA;1/CYC complex and the G2/M-specific CDKB1;1/CYCA2;3 complex, a major player in regulating the onset of endoreduplication (Boudolf et al. 2009), are the principal targets to be inhibited.

To drive the onset of endoreduplication, three modules of control co-exist as to account for the suppression of mitotic CDK/CYC activities (Tourdot et al. 2023). These modules involve the potential post-translational inhibitory phosphorylation of the CDK itself, the inactivation of the CDK/CYC complex via the binding of specific CDK inhibitors, and the selective degradation of the regulatory CYC subunit via the 26S proteasome pathway. In this latter module, a specific E3-type ubiquitin ligase, named the ANAPHASE PROMOTING COMPLEX/CYCLOSOME (APC/C), targets the CYC subunit for proteolysis (Willems and De Veylder, 2022). This mechanism requires the presence of activator proteins, namely the APC10 subunit in coordination with the CELL CYCLE SWITCH 52 (CCS52) protein, which recognize and bind the substrate harboring the specific conserved amino acid motif called the Destruction box (D-box), especially present in CYC, to be ubiquitinated.

The CCS52 proteins are the plant version of the CDC20 HOMOLOG1 (CDH1)/FIZZY-RELATED (FZR) protein (Sigrist and Lehner, 1997; Visintin et al. 1997; Cebolla et al. 1999), which is characterized by the presence of several conserved domains: seven WD40 repeats span the middle part of the protein and facilitate protein interactions; the N-terminal region harbors the C-box and the CDH1-specific motif (CSM); an IR motif is present at the C-terminus. Altogether the C-box, the CSM and the C-terminal IR residues are necessary for the interaction with the APC/C (Tarayre et al. 2004).

Plant genomes encode two subclasses of CCS52 proteins: an A type (CCS52A) and a plant specific B type (CCS52B) (Tarayre et al. 2004; Fülop et al. 2005; Willems and de Veylder, 2022). The model plant Arabidopsis possesses two A-type proteins, AtCCS52A1 and AtCCS52A2, and one B type, AtCCS52B. AtCCS52A1 and AtCCS52A2 share redundant functions in the regulation of mitotic arrest and the transition towards the endocycle (Larson-Rabin et al. 2009; Baloban et al. 2013). However, they display a functional diversification according to their tissue-specific expression pattern. Especially during root development, AtCCS52A1 controls the timing of cell cycle exit within the root elongation zone, and AtCCS52A2 regulates the root apical meristem (RAM) organization by maintaining the low cell proliferation status within the quiescent center (Vanstraelen et al. 2009). Interestingly, AtCCS52A2 plays also this role in meristem maintenance and organization within the shoot apical meristem (SAM) (Vanstraelen et al. 2009; Liu et al. 2012).

In tomato, two *CCS52* genes have been reported so far, namely *SlCCS52A* and *SlCCS52B*, for which only the functional study of *SlCCS52A* was carried out (Mathieu-Rivet et al. 2010). The down-regulation and the overexpression of SlCCS52A resulted respectively, in a reduction and an amplification of endoreduplication in fruit pericarp that ultimately impacted cell size and consequently the fruit growth dynamics (Mathieu-Rivet et al. 2010).

In this study, we report the identification of a second *SlCCS52A* gene that we named *SlCCS52A2,* based on its percentage of identity with Arabidopsis homologous sequences. In light of this discovery, we revisited the functional characterization of the two *SlCSS52A* genes using CRISPR-Cas9 knock-out mutant lines, as to differentiate their respective function in tomato plant and fruit development. We here show that both genes regulate negatively cell divisions albeit via different mechanisms, thus sharing partially redundant functions with their Arabidopsis homologues, since only SlCCS52A1 is involved in the regulation of endoreduplication and SlCCS52A2 plays an important role in the regulation of meristem maintenance.

## Materials and methods

### Plant material and growth conditions

Tomato (*Solanum lycopersicum*, cv. MicroTom) wild-type (WT) plants and CRISPR-Cas9 mutants were grown in soil under long-day photoperiods (15 h day/9 h night). Daytime and night-time temperatures were 25-29°C and 17-19°C, respectively. Fruit production was either unlimited or limited by keeping only the first two inflorescences, each carrying a maximum of 6 flowers on the main shoot.

### Amino-acid sequence comparison

The protein sequences of AtCCS52A1 (AT4G22910), AtCCS52A2 (AT4G11920), AtCCS52B (AT5G13840), SlCCS52A1 (Solyc08g080080), SlCCS52A2 (Solyc12g056490) and SlCCS52B (Solyc06g043150) were compared using the BLAST-P algorithm (https://blast.ncbi.nlm.nih.gov/Blast.cgi). The alignment of tomato and Arabidopsis CCS52A proteins was done using the CUSTALW software (https://www.genome.jp/tools-bin/clustalw). Protein domains were determined using InterPro (http://www.ebi.ac.uk/interpro) and according to the literature (Schwab et al. 2001; Sørensen et al. 2001; Tarayre et al. 2004; Fülöp et al. 2005).

### Vector constructions and plant transformation

CRISPR-Cas9 constructs targeting *SlCCS52A1* and *SlCCS52A2* were produced as described in Bollier et al. (2018), except for the use of a plant codon optimized Cas9 version (Addgene plasmid no. 112079) and the final destination vector was replaced by plasmid pICSL4723 (Addgene plasmid no. 86172). Plant transformation and generation of homozygous mutated lines were performed as described in Bollier et al. (2018). The sequences of the primers used are provided in **Supplemental Table 1**.

### Fruit phenotypic analysis

Fruits from 12 plants per line were harvested at different developmental stages, from anthesis to Red Ripe stage. The fruits were weighed and then cut at the equatorial region to be subsequently imaged using a Nikon D5300 camera. The pictures were analyzed using the ImageJ software (https://imagej.nih.gov/ij/), as to measure fruit diameter, fruit height and pericarp thickness. All the pictures included an internal calibration. Fruit diameter was measured at the equatorial region in two directions and averaged. The pericarp thickness values corresponded to the average of six measurements distributed around the equatorial section.

### SAM imaging

Seeds were germinated on ¼ Murashige-Skoog medium, and germination was scored as radicle emerged from the seed coat. Seedlings were then dissected with a syringe needle and tweezers to observe the SAM using a Zeiss Stemi 508 stereomicroscope equipped with an Axiocam ERc 5s camera (Carl Zeiss AG, Oberkochen, Germany).

### Cytological analysis

Equatorial fragments of pericarp tissue and ovaries were fixed in FAA (4% Formaldehyde, 50% Alcohol, 5% Acetic Acid, v:v:v) under vacuum infiltration at 20 kPa for 15 min. The fixative was then renewed and the fixed tissue samples were kept in the fixative solution overnight at 4°C. A microtome with vibrating blade HM 650V (Thermo Fischer Scientific, Walldorf, Germany) was used to cut 50 to 150 µm-thick sections depending on the fruit stage. The sections were transferred in 1X Phosphate Buffer Saline (PBS: 137 mM NaCl, 2.7 mM KCl, 10 mM Na_2_HPO_4_, 1.8 mM KH_2_PO_4_, pH=7). The PBS was replaced by PBS-staining solution containing DAPI and Calcofluor white M2R (Sigma-Aldrich, St Louis, MO, USA) at a final concentration of 20 µg/mL and 1.33 µg/mL respectively, and the incubation lasted for 15 minutes. After three washes of 5 minutes with PBS, the sections were then mounted with Citifluor AF1™ (Electron Microscopy Science, Morganton, PA, USA) to reduce fluorescence fading. Images were acquired with a Zeiss LSM880 confocal laser scanning microscope using a dry objective 20x/NA 0.8. For Calcofluor and DAPI visualization, excitation was done at 405 nm and fluorescence emission collected at 420-480 nm. The cell walls were manually outlined using the SketchBook software (https://www.sketchbook.com) and cell size was determined using the Image J software.

Embryos were extracted from seeds soaked overnight and then fixed in PFA (Formaldehyde 4% in 1X PBS) under vacuum infiltration at 20 kPa for 15 min twice. The embryos were kept in the fixative solution overnight at 4°C. The fixative solution was removed and replaced by 1X PBS and then dehydrated through a graded ethanol, histosol, and paraffin wax series before being embedded in paraffin wax. The embryos were sectioned (8 µm thick) in longitudinal direction, de-paraffinized and stained with Calcofluor white M2R. The slices were imaged with a Zeiss LSM880 confocal laser scanning microscope using an oil objective 40x/NA 1.3, and analyzed with ImageJ software.

To assess the synchronization and bilateral symmetry of embryo development, a Cotyledon Asymmetry Index was calculated for each individual embryo using the absolute difference between the left and right cotyledon emergence angles, determined by measuring the angle between the meristem dome and the cotyledon on both sides of each embryo section.

### DNA ploidy analysis

DNA ploidy measurements on nuclei isolated from frozen fragments of fruit pericarp, were performed using a CyFlow Space flow cytometer (Sysmex Partec GmbH, Görlitz, Germany) as described in Renaudin et al. (2023). Ploidy profiles were then analyzed with the FloMax software (Sysmex Partec GmbH). The percentage of all ploidy levels was calculated from the raw counts obtained through gating the regions of each peak. The 2C nuclei in 30 DPA, Breaker stage and Red Ripe fruits was set as zero since the corresponding peaks were in the background noise. The Mean C value (MCV) of each histogram was calculated as the sum of each C value class weighed by its frequency, as defined by Cheniclet et al. (2005).

### RNA Extraction and RT-qPCR Analysis

Total RNA was extracted from fruits, dissected floral buds (ovaries) at different stages, meristems or plant tissues using TRIzol^TM^ reagent (Thermofisher Scientific, Villebon Courtaboeuf, France) following the manufacturer’s instructions. RNA was purified using RNeasy Mini Kit and RNase-free DNase Set (Qiagen, Les Ulis, France) according to the manufacturers’ instructions. The reverse transcription of 1 µg of RNA for each sample was performed using an iScript cDNA Synthesis Kit (Bio-Rad, http://www.bio-rad.com/). For each sample, three biological replicates and three technical replicates per biological replicate were analyzed using GoTaq qPCR MasterMix (Promega, http://www.promega.com/) and a CFX96 real-time system (Bio-Rad). The relative expression was measured using three house-keeping genes encoding beta-tubulin (*SlTUBULIN*; Solyc04g081490), a mitochondrial ADT/ATP translocator (*SlMITOK;* Solyc11g062130) and nucleoside diphosphate kinase (*SlNUDK*; Solyc01g089970) for fruit and ovaries. For meristems, genes encoding SlTUBULIN and Eukaryotic Initiation Factor 4A (*SlEIF4A*; Solyc12g095990) were used as house-keeping. The sequences of the primers used are provided in **Supplemental Table 1**.

### FISH experiment

Fluorescent in situ hybridization experiments were performed on 150 µm-thick equatorial fragments of pericarp tissue as described in Tourdot et al. (2024), using a TexasRed labelled oligonucleotide probe targeting the 5S rDNA sequence (probe sequences provided in **Supplemental Table 1**).

## Results

### Like Arabidopsis, the tomato genome contains three *CCS52* homologous genes

Originally, two *CCS52* genes were reported in tomato, namely *SlCCS52A* (*Solyc08g080080*) and *SlCCS52B* (*Solyc06g043150*) (Mathieu-Rivet et al. 2010). Using a BLAST analysis and SlCSC52A amino acid sequence as a query on the SL4.0 version of the tomato genome sequence (Tomato Genome Consortium, 2012), we identified a third sequence: *Solyc12g056490*. *Solyc12g056490* encodes a protein of the CSS52A type as it displays 83% of identity with the SlCCS52A primary sequence and only 59 % with that of SlCCS52B. Compared to the Arabidopsis primary sequences, the original SlCCS52A sequence and that coded by Solyc12g056490 are closer to AtCCS52A1 and AtCCS52A2 respectively. Therefore, we renamed *SlCCS52A* into *SlCCS52A1*, and attributed the name of *SlCCS52A2* to this new sequence. SlCCS52A1 and SlCCS52A2 differ mainly within the N-terminal region of the protein prior to the first WD-repeat, and display highly conserved regulatory domains, especially the C-Box and CSM motifs (**Supplementa**l **Figure 1**).

Using the ePlant (Waese and Provart 2017), TomExpress (Zouine et al. 2017) and Tomato Expression Atlas (Shinozaki et al. 2018) databases, the analysis of the expression pattern in tomato revealed that *SlCCS52A1* is expressed throughout the entire plant, with a very high expression in leaves, unopened flowers and very young fruits, while *SlCCS52A2* transcripts are almost absent in leaves and roots, but highly expressed in unopened flowers. Both genes are increasingly expressed in the SAM and RAM of developing seedlings (**Supplemental Figure 2A**), with a predominant expression of *SlCCS52A2* in the SAM.

Since both *SlCCS52A* genes are expressed in unopened flowers and young fruits, we detailed further their expression during ovary and early fruit development under our own experimental conditions, using the tomato cultivar MicroTom, which was used to produce mutant lines. In ovaries and during early fruit development, *SlCCS52A1* and *SlCCS52A2* displayed a similar pattern of expression, albeit the level of *SlCCS52A1* transcripts was higher than that of *SlCCS52A2*. The expression of *SlCCS52A1* and *SlCCS52A2* decreased steadily between the 3 mm bud stage (stage 9) (Brukhin et al. 2003) until 4 days post-anthesis (DPA) (**Supplemental Figure 2B**). During fruit development, the level of *SlCCS52A1* transcripts reached a plateau between 10 and 20 DPA, *i.e.* when fruit growth is highly sustained by endoreduplication-driven cell expansion (Mauxion et al., 2021), while that of *SlCSS52A2* transcripts did not significantly change and remained at a basal level, way below that of *SlCCS52A1* (**Supplemental Figure 2C**).

In conclusion, *SlCCS52A1* and *SlCCS52A2* shared the same territories of expression, but with different levels and/or timing of expression.

### The loss-of-function of *SlCCS52A1* and *SlCCS52A2* affects both plant vegetative- and fruit development

As to compare the role of SlCCS52A1 and SlCCS52A2, loss-of-function (KO) plants were generated using the CRISPR/Cas9 gene editing technology in the cv. MicroTom background. To knock out *SlCCS52A1* and *SlCCS52A2*, two single-guide RNAs (sgRNAs) were designed close to the start codon, to create a frameshift or an early stop codon resulting in dysfunctional proteins. Three independent homozygous KO lines for each gene were selected, referred to as *Slccs52a1-1, Slccs52a1-2* and *Slccs52a1-3*, and *Slccs52a2-1, Slccs52a2-2* and *Slccs52a2-3*. All these lines harbored a single base insertion, indicated in brackets as follows: *Slccs52a1-1* (310-311insT)*, Slccs52a1-2* (310-311insT), *Slccs52a1-3* (310-311insA), *Slccs52a2-1* (129-130insG), *Slccs52a2-2* (129-130insG) and *Slccs52a2-3* (129-130insA) (**Supplemental Figure 1 and 3A**). As a result, all these mutations created a frameshift leading to a premature stop codon and predicting the production of shortened proteins devoid of essential functional domains (**Supplemental Figure 1 and 3B**).

*Slccs52a1* KO plants in cv. MicroTom were affected in their vegetative development showing a decrease in plant height (**Figure 1A**), similarly to what was previously reported in cv. Wva106 (Mathieu-Rivet et al. 2010). On the contrary, plant height in the *Slccs52a2* mutants was not affected compared to that of wild type plants (**Figure 1B**). However, *Slccs52a2* mutants developed a striking phenotype characterized by the production of two shoots (**Figure 1B**), already initiated before the full development of the cotyledons (**Supplemental Figure 4A**), and most of the time producing duplicated inflorescences (**Supplemental Figure 4B**).This ‘double shoot’ phenotype is reminiscent of that observed in the Arabidopsis *Atccs52a2-3* mutant, as the result of shoot apex fasciation (Vanstraelen et al. 2009; Liu et al. 2012).

**Figure 1.**
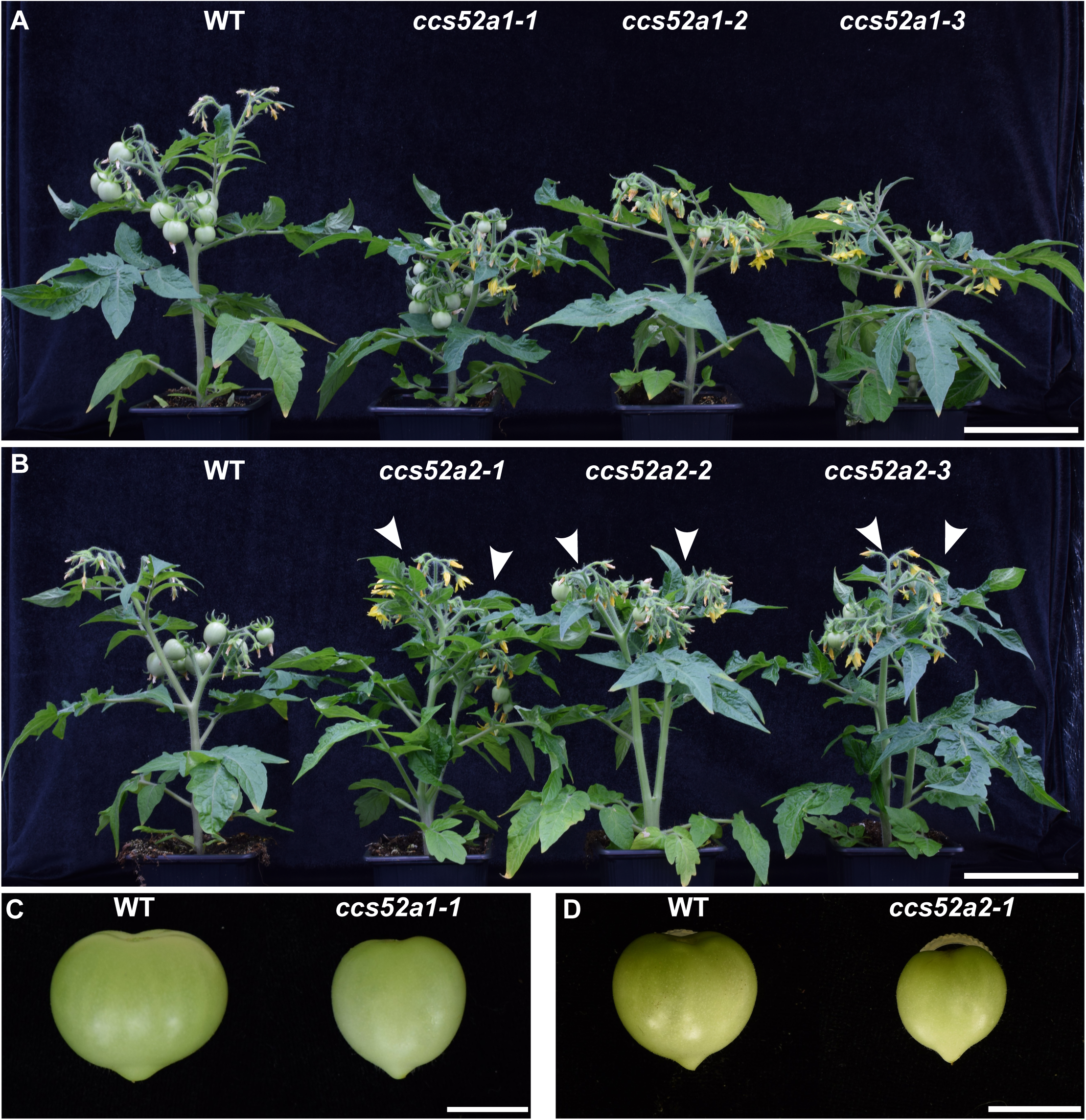
Comparative growth phenotypic analysis of *Slccs52a1* and *Slccs52a2* CRISPR-Cas9 knock-out plants. **A** and **B**) Plant growth phenotype of *Slccs52a1* (**A**) and *Slccs52a2* (**B**) plants at 60 days post germination compared to WT. Arrowheads point at the fasciated shoots in *Slccs52a2* mutant lines. *Slccs52a1* and *Slccs52a2* mutant lines were obtained from two separate cultures, so that plants and fruits are compared with their corresponding WT controls. Scale bar = 7 cm. **C** and **D**) Phenotype of *Slccs52a1-1* (**C**) and *Slccs52a2-1* (**D**) fruits at 30 DPA compared to WT. Scale bar = 1 cm.

The mutations in *SlCCS52A1* and *SlCCS52A2* impacted fruit growth in the corresponding mutants, as illustrated in *Slccs52a1-1* and *Slccs52a2-1* used as representative lines (**Figure 1C-D**). At the end of the fruit growth period (at 30 DPA), fruits from the *Slccs52a1* mutant lines were considerably smaller than that in WT (**Figure 2A)**. Such a decrease in fruit weight was also observed in *Slccs52a2* KO lines (**Figure 2B-C**). In addition, pericarp thickness was highly decreased in the fruits from all *Slccs52a1* mutant plants (**Figure 2D**), while it was unaffected in the *Slccs52a2* fruits (only significantly decreased in line *Slccs52a2-3*) (**Figure 2E-F**). Since fruit growth is mostly sustained by endoreduplication-driven cell expansion at 15 DPA and thereafter (Mauxion et al., 2021), we assessed DNA ploidy levels in pericarp of the *Slccs52a1* and *Slccs52a2* mutant fruits at 30 DPA (**Figure 2G-I, Supplemental Figure 5C**). Impairing the function of SlCSS52A1 induced a severe decrease in endoreduplication levels within the pericarp of fully-grown fruits when compared to WT (**Figure 2G**). On the contrary, the DNA ploidy levels in *Slccs52a2* fruits were almost unaffected (only significantly decreased in line *Slccs52a2-*3) (**Figure 2H**), revealing that the endoreduplication level in fully-grown fruits appeared as a major significant difference between fruits from the *Slccs52a1* and *Slccs52a2* mutants (**Figure 2I**).

**Figure 2.**
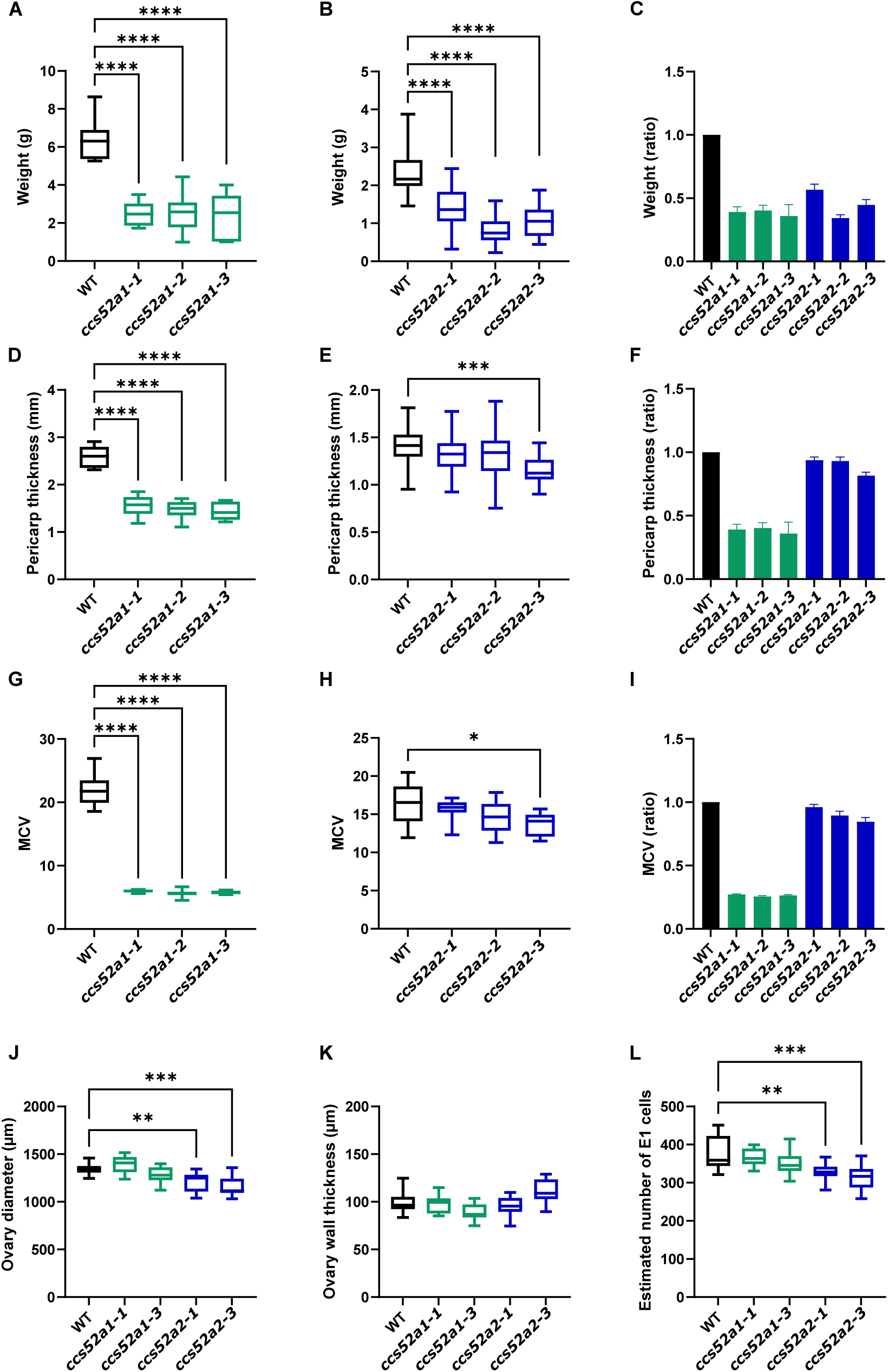
Comparative phenotypic analysis of fruits from *Slccs52a1* and *Slccs52a2* mutants. **A**-**C**) Determination of the mean fruit weight at 30 DPA, in *Slccs52a1* (**A**) and *Slccs52a2* (**B**) mutants, and mean 30 DPA fruit weight ratio compared to WT fixed at 1 (**C**). **D**-**F**) Determination of the pericarp thickness of *Slccs52a1* (**D**) and *Slccs52a2* (**E**) fruits, and pericarp thickness ratio compared to WT fixed at 1 (**F**). **G-I**) Determination of the mean C-value (MCV) in *Slccs52a1* (**G**) and *Slccs52a2* (**H**) fruit pericarp, and MCV ratio compared to WT fixed at 1 (**I**). **J**-**L**) Determination of the mean ovary diameter (**J**), the mean ovary wall thickness (**K**), and estimation of the number of cells in the outer E1 cell layer in ovaries (**L**) at anthesis, from *Slccs52a1* and *Slccs52a2* mutants. n > 10 ovaries from 6 plants per line. (**A**-**I**) Since the mutant lines were not cultivated at the same time, the results are shown in comparison with the corresponding WT controls. n > 12 fruits from 6 plants per line. Statistical analysis was as follows: Kruskal-Wallis test with post hoc Dunn multiple comparison test (**A**, **B**, **D**, **E**, **G** and **H**); one-way ANOVA with Tukey’s multiple range test (**J**) or Dunnett’s multiple comparisons test (**K**-**L**). *\*P* < 0.05; *\*\*P* < 0.01; *\*\*\*P* < 0.001; *\*\*\*\*P* < 0.0001.

To trace back the origin of this effect on fruit size, we analyzed growth parameters at the very beginning of fruit development, *i.e.* in ovaries harvested at anthesis. The ovary diameter was unchanged in the *Slccs52a1* mutant lines when compared to WT (**Figure 2J**), as well as the ovary wall thickness (**Figure 2K**). A kinematic analysis of fruit growth-related parameters in the *Slccs52a1* lines demonstrated that the observed decrease in fruit weight and pericarp thickness was initiated after 12 DPA, and clearly corresponded to a slowdown in fruit growth which lasts until fruit maturation (**Supplemental Figure 5**). On the contrary, the ovary diameter at anthesis was significantly decreased in the *Slccs52a2* mutant lines (**Figure 2J**), while the ovary wall thickness remained unchanged (**Figure 2K**). Periclinal cell divisions were thus not affected in the ovary of *Slccs52a2* mutant lines, whereas anticlinal cell divisions were, as the number of cells in the E1 outer epidermis cell layer was decreased when compared to WT (**Figure 2L**), pointing out at another functional discrepancy between the two genes.

In conclusion, SlCCS52A1 and SlCCS52A2 are both required for the regulation of fruit growth, as their loss of function resulted in a severe reduction in fruit size and weight. However, while SlCCS52A1 induces endoreduplication to sustain fruit growth, SlCCS52A2 seems to regulate ovary and fruit growth independently from endoreduplication.

### Impairing endoreduplication in the *Slccs52a1* mutants not only alters cell size, but also induces defects in the nuclear structure of pericarp cells

During early fruit development, cell divisions are restricted to the epidermal E1 and E2 cell layers and to the outer mesocarp M’ cell layers, until 9 DPA in cv. Wva106 (Renaudin et al. 2017). Thereafter fruit growth is driven exclusively by cell expansion. In the central mesocarp (M cell layers), cell expansion is initiated already before anthesis, resulting in the formation of very large cells in fully-grown fruits, as illustrated in **Figure 3A**.

**Figure 3.**
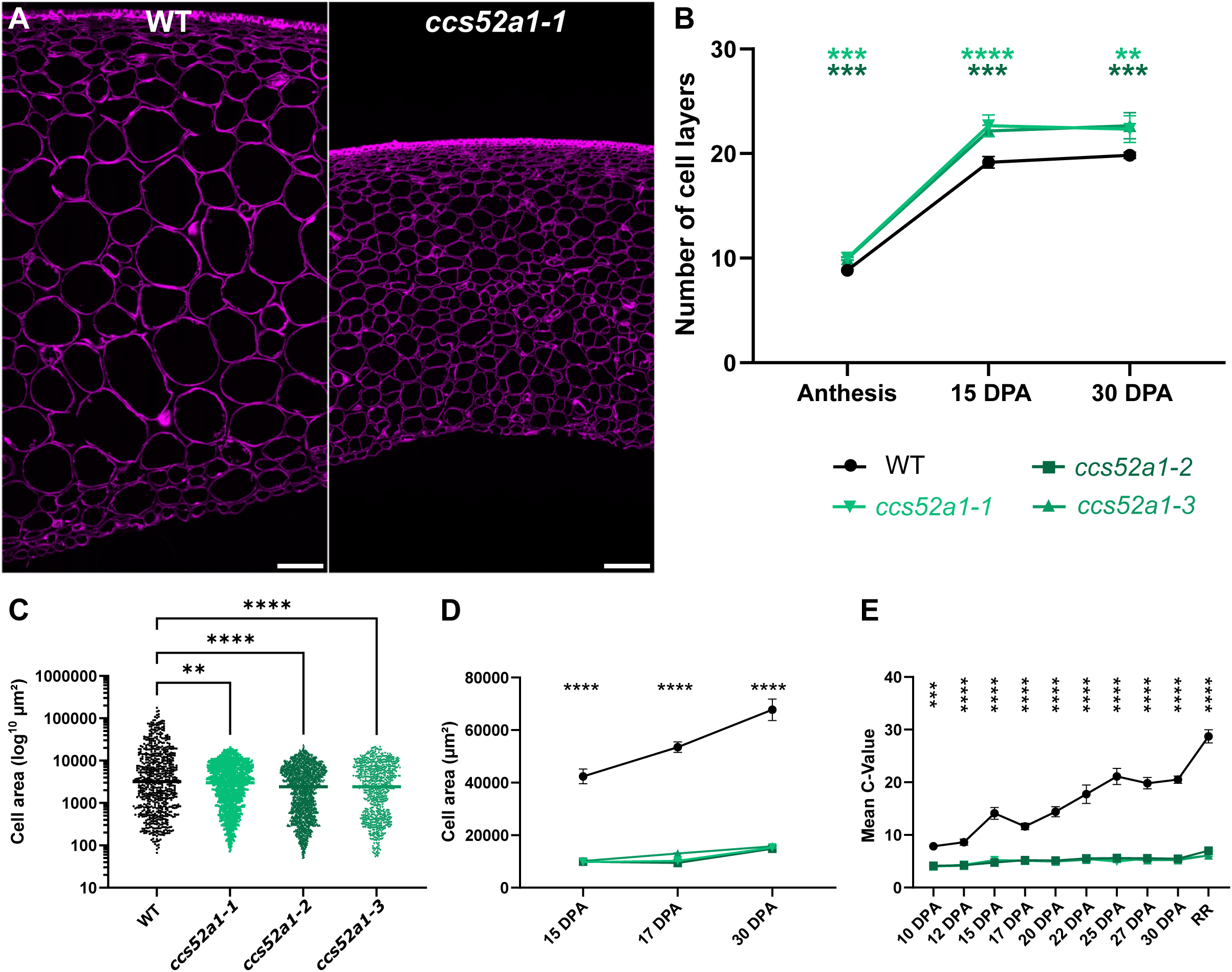
Histological characterization of *Slccs52a1* fruit pericarp. **A**) Semi-thin sections (150 µm thick) of pericarp stained with calcofluor from 30 DPA fruits of WT and *Slccs52a1-1* used as a representative line. Scale bar = 200µm. **B**) Evolution of the number of cell layers across the pericarp during fruit development in *Slccs52a1* fruits compared to WT. **C**) Cell size determination in the mesocarp tissue of *Slccs52a1* fruits compared to WT. **D**) Evolution of the size of the 20 largest cells in central mesocarp during fruit development in *Slccs52a1* fruits compared to WT. **E**) Evolution of Mean C-value (MCV) during fruit development in *Slccs52a1* fruits compared to WT. (**B**-**E**) n > 3 fruits per stages from 12 plants per line. Statistical analysis was as follows: ordinary two-way ANOVA and Dunnett’s multiple comparisons test, with individual variances (**B**, **D** and **E**); Kruskal-Wallis test and Donn’s multiple comparisons test (**C**). *\*\*P* < 0.01; *\*\*\*P* < 0.001; *\*\*\*\*P* < 0.0001.

The reduction in fruit size in the *Slccs52a1* lines went alongside with a reduction in pericarp width, as illustrated in *SlccS52a1-1* (**Figure 3A**). As to explain the origin of this thinner pericarp, we performed a histological analysis using sections of *Slccs52a1* ovary wall at anthesis and fruit pericarp at 15 and 30 DPA. The number of cell layers across the pericarp tissue in WT fruits almost doubled between anthesis and 15 DPA, and remained unchanged until 30 DPA (**Figure 3B**). In *Slccs52a1* fruits, the number of pericarp cell layers was already slightly higher at anthesis and clearly increased at 15 DPA, indicating a higher rate of cell divisions when compared to WT fruits (**Figure 3C**). A significant decrease in the size of M’ and M cells within the mesocarp, was observed in all three *Slccs52a1* mutant lines at 30 DPA (**Figure 3C**). The size of the 20 largest cells in a central mesocarp section was already strongly decreased at 15 DPA, and remained unchanged until the end of fruit growth, while the size of the 20 largest cells in WT increased 1.6-fold between 15 and 30 DPA (**Figure 3D**). In fully-grown fruits, the largest cells within the mesocarp of *Slccs52a1* fruits reached only ∼16 000 µm^2^ in average, compared to ∼68 000 µm^2^ in WT.

These alterations in cell size observed in the *Slccs52a1* mutants were correlated with a strong decrease in the level of endoreduplication all along fruit development (**Figure 3E, Supplemental Figure 5C**), which clearly matched with the slowdown in *Slccs52a1* fruit growth. This reduction in ploidy levels started as early as at 10 DPA and remained thereafter (**Figures 3E**), as *Slccs52a1* fruits failed to produce the highest ploidy levels encountered in WT until the end of growth (**Supplemental Figure 5C**). Indeed only 4C, 8C and seldomly 16C DNA ploidy levels could be detected in *Slccs52a1* fruits.

In the *Slccs52a1* mutant fruits, the small mesocarp cells were also characterized by the presence of additional cell walls, dividing the parental cells (**Figure 4A**). This phenomenon seemed to occur across the whole mesocarp region, but with a higher proportion in the inner mesocarp. In this zone, several clusters of ‘divided’ cells could be observed, forming a region of disordered cellular organization. Most of the time, these additional cell walls divided the parental cells asymmetrically (**Figure 4B**), and in the most extreme cases multiple cell walls appeared in odd orientations (**Figure 4C**). While such additional cell walls are never detected in the WT mesocarp tissue, the production of these ‘divided’ cells in the mesocarp of *Slccs52a1* fruits increased between 15 and 30 DPA (**Figure 4D**). Interestingly, each daughter cells resulting from this cell division contained a nucleus localized at the vicinity of the newly formed cell wall (**Figure 4B**). Therefore, these additional cell walls witnessed the occurrence of mitotic events at late stages of fruit development in the *Slccs52a1* mutants, when cell divisions do not proceed anymore in WT fruits. The enhanced expression of cell division-related genes, encoding cell cycle G2/M-phase specific proteins such as CDKB1, CDKB2 and CYCB2;4 (De Veylder and Inzé, 2006), and plant cytokinesis-associated proteins such as KNOLLE, MAP65-3 and EXO70A (Lauber et al. 1997; Smertenko et al. 2017), did support this observation (**Supplemental Figure 6**).

**Figure 4.**
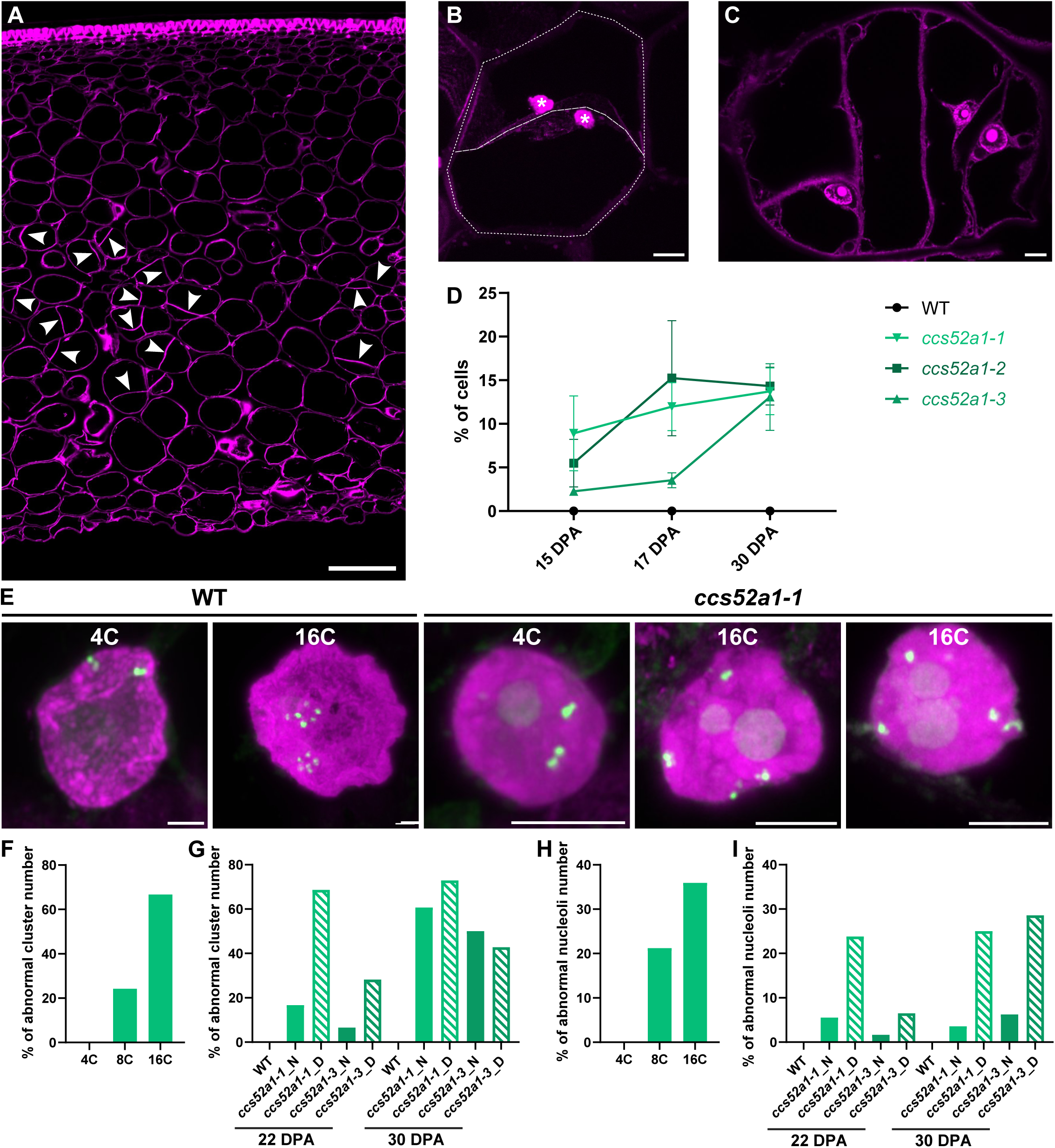
Cellular and nuclear defects in the pericarp of *Slccs52a1* fruits. **A**) Semi-thin sections (150 µm thick) of pericarp from *Slccs52a1-1* 30 DPA fruit, used as a representative line, stained with DAPI and calcofluor enabling the visualization of nuclei and cell walls respectively. White arrows indicate the presence of unusual cell walls. Scale bar = 200 µm. **B**) Maximum intensity projection of a divided mesocarp cell. Asterisks point at the daughter cell nuclei and dotted line at the cell wall. Scale bar = 20 µm. **C**) Maximum intensity projection of a mesocarp cell showing multiple division planes. Scale bar = 10 µm. **D**) Evolution of the proportion of cells showing an unusual cell wall during fruit development. **E**) Maximum intensity projection of pericarp nuclei stained with DAPI (magenta) and a 5S rDNA FISH probe (green). From left to right: WT 4C and 16C nuclei; a *Slccs52a1* 4C nucleus; two distinct *Slccs52a1* 16C nuclei showing multiple clusters of 5S rDNA loci and multiple nucleoli. Scale bar = 2 µm. **F**) Proportion of abnormal clusters of 5S rDNA loci according to ploidy levels in *Slccs52a1* nuclei at 30 DPA. **G**) Proportion of abnormal clusters of 5S rDNA loci in *Slccs52a1* nuclei from normal undivided cells (noted as N) versus ‘divided’ cells (noted as D), at two developmental stages (22 and 30 DPA). **H**) Proportion of abnormal nucleoli number according to ploidy levels in *Slccs52a1* nuclei at 30 DPA. **I**) Proportion of abnormal nucleoli in *Slccs52a1* nuclei from normal undivided cells (noted as N) versus ‘multi-divided’ cells (noted as D), at two developmental stages (22 and 30 DPA). **F** and **H**) n > 25 nuclei from 3 fruits per line. **G** and **I**) n > 30 nuclei from 6 fruits per line.

To test whether cells displaying additional cell walls are polyploid, we measured the DNA ploidy level using a Fluorescence *In Situ* Hybridization (FISH) approach on pericarp sections from fruits at 30 DPA (**Figure 4E**), as described in Tourdot et al. (2024). As a rationale of this approach, the use of a DNA probe targeting a single genomic locus, in this case the 5S rDNA sequence, allows to determine the DNA ploidy level, as each hybridization dot highlights a single chromatid; then the number of counted fluorescent dots (n loci) corresponds to the ploidy level (nC DNA content) (Bourdon et al. 2011; Tourdot et al. 2024). As illustrated for 4C and 16C nuclei within WT fruit pericarp, the hybridization of the 5S rDNA probe resulted in a distribution of fluorescent dots according to two distinct signal clouds (which will be called further on ‘dot clusters’), harboring the expected number of loci (**Figure 4E**). In 4C nuclei from *Slccs52a1* fruit mesocarp, four hybridization dots were counted within 2 clusters encompassing 2 dots each (**Figure 4E**), similarly to what could be observed in WT. However, several aberrant clusters were observed in nuclei with higher ploidy levels, such as in the rarely observable16C nuclei, making difficult and uncertain the proper quantification of ploidy levels. Assuming that genome duplication was complete in *Slccs52a1* nuclei, we attributed the most likely ploidy level by counting the dots in the different clusters observed. In 16C nuclei from *Slccs52a1* fruits, three, four or even six clusters could be observed (**Figure 4E**). The occurrence of these aberrant clusters seemed to increase according to ploidy levels, as 24% and 67% of the 8C and 16C nuclei respectively, presented additional clusters of dots (**Figure 4F**). Interestingly, the proportion of aberrant clusters in *Slccs52a1* nuclei was more pronounced in mesocarp cells displaying multiple cell division planes, and this trend tended to increase according to fruit development stage (**Figure 4G**). In addition, nuclei of *Slccs52a1* mesocarp cells also displayed an increased number of nucleoli, while WT nuclei contained a single nucleolus (**Figure 4E**). Similarly to aberrant clusters, the occurrence of additional nucleoli was found dependent on the ploidy levels, since 21% and 36% of the 8C and 16C nuclei respectively harbored more than one nucleolus (**Figure 4H**), and on the cell status (*i.e*. ‘normal’ *versus* ‘divided’ cells) and fruit development stage (**Figure 4I**).

In conclusion, we confirmed that *SlCCS52A1* functions in the control of endoreduplication during fruit growth. Moreover, we demonstrated that SlCCS52A1 regulates negatively cell division prior to trigger endoreduplication, as unusual cell divisions occurred within the mesocarp tissue of *Slccs52a1* fruits, indicating that cell division could resume in endoreduplicated cells.

### SlCCS52A2 is involved in meristem maintenance

The *Slccs52a2* mutant plants developed systematically two shoots, and ultimately harbored smaller fruits than WT plants (**Figures 1 and 2**). We thus aimed at determining whether this decrease in fruit size was due to the presence of two shoots, putatively restricting proper carbon allocation during fruit development. Fruit load in WT and *Slccs52a2* plants was restricted to two trusses each harboring 6 fruits, *i.e.* 12 fruits for WT plants and 24 for ‘double-shooted’ *Slccs52a2* plants. *Slccs52a2* plants bearing a single shoot (after removal of the second one) referred to as *Slccs52a2-cut*, were then grown (**Supplemental Figure 7A)**. This material allowed us to compare the difference in fruit weight within each truss, and within each shoot, and between *Slccs52a2* plants bearing one or two shoots (**Supplemental Figure 7B-C)**. The decrease in fruit size observed in the *Slccs52a2* mutants did not result from a change in source-sink relationships related to the ‘double-shoot’ phenotype, as no significant differences could be seen between the *Slccs52a2-cut* plants and the *Slccs52a2* plants. SlCCS52A2 thus seems to be involved in the direct regulation of ovary and fruit growth, probably through the regulation of periclinal cell divisions, since at 30 DPA neither cell layer number nor average cell area was altered (**Supplemental Figure 7D-E)**.

The “double shoot” phenotype in the *Slccs52a2* mutants was clearly visible in young seedlings at 10 days post germination (DPG) (**Supplemental Figure 4A**). To understand the origin of this phenotype, we dissected seedlings early after germination to visualize the SAM. At 2 DPG, seedlings of the *Slccs52a2-1* line were smaller than WT, and their root system was underdeveloped and swollen (**Figure 5A**). At this stage, the SAM of WT seedlings gave rise to three leaf primordia that have already emerged (**Figure 5B**), while *Slccs52a2-1* seedlings displayed 4 leaf primordia arising from a large meristematic structure seemingly corresponding to two fused meristems (**Figure 5C**). A small groove separating the four primordia could be seen, and may correspond to the zone of the future separation between the two SAMs (**Figure 5C**). At 4 DPG, a single primary SAM gave rise to four leaves in WT seedlings (**Figure 5D-F**). The growth of 4 DPG-old *Slccs52a2-1* seedlings was still retarded when compared to WT, and root ramification could be observed (**Figure 5G**). The dissection of the apical part of *slccs52a2-1* seedlings revealed the presence of two distinct SAMs producing 2 leaf primordia each (**Figure 5H**). Interestingly, these two meristems were in most cases of quite similar size, but it happened that they could differ, depending on the plant observed, even within the same mutant line (**Figure 5I-J**). Ultimately, this may explain the discrepancy in development of ‘double shoot’ *Slccs52a2* plants that can be observed in the greenhouse (**Supplemental Figure 4C**), *i.e.* plants with equally developed shoots or plants displaying one growth-retarded shoot out of two.

**Figure 5.**
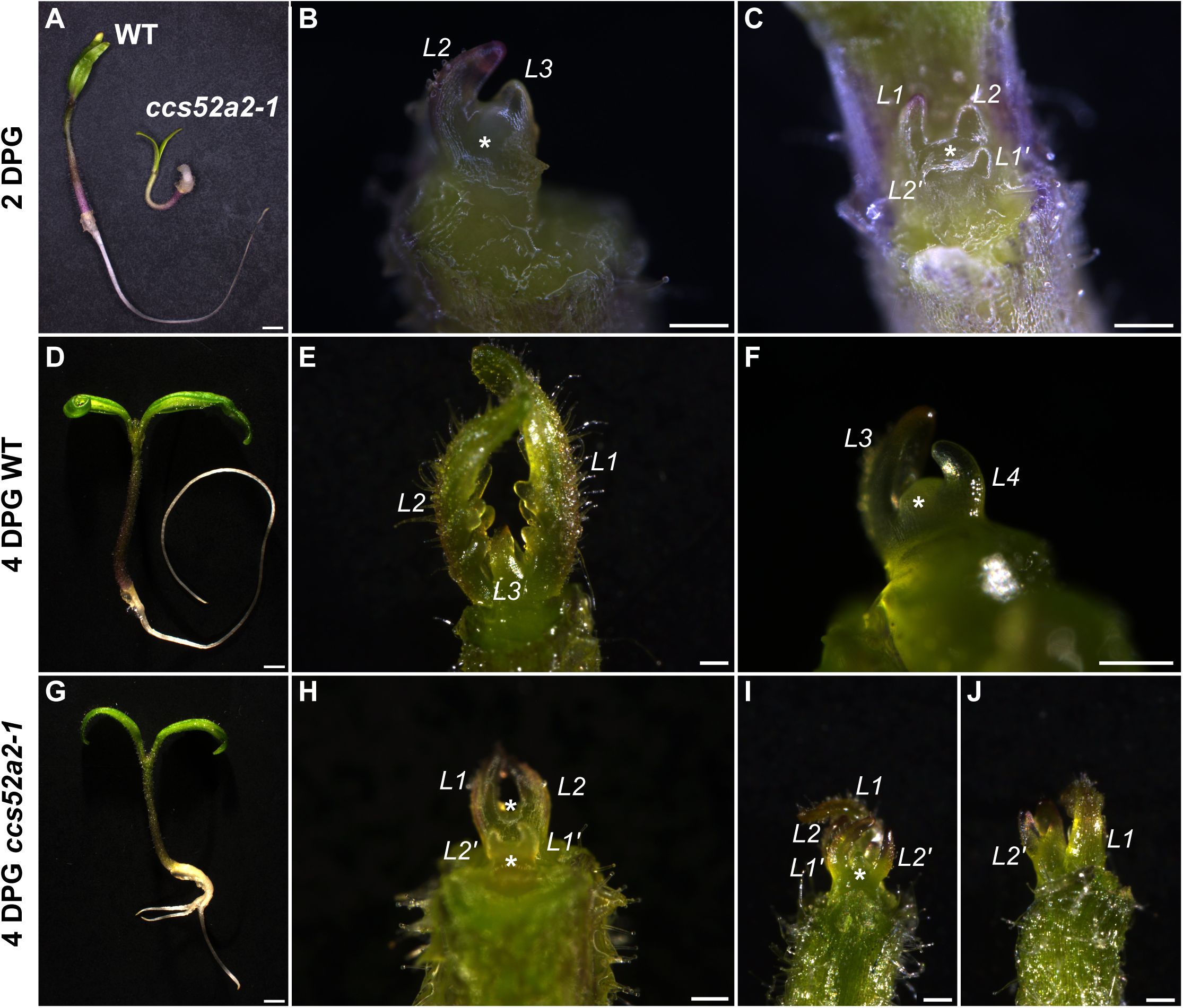
Phenotypic analyses of the shoot apical meristem in the *Slccs52a2* mutant during seedling growth. **A**) Growth phenotype of *Slccs52a2-1* seedling, used as a representative line, at 2 DPG compared to WT. Scale bar = 2 mm. **B-C**) Dissected seedling from WT (**B**) and *Slccs52a2-1* mutant (**C**) at 2 DPG, showing the SAM (marked with an asterisk) and emerging leaf primordia (annotated following the order of emergence). Note that the L1 leaf primordium is not visible on the picture. Scale bar = 200 µm. **D**) Growth phenotype of WT seedling at 4 DPG. Scale bar = 2 mm. **E-F**) Two different views of dissected seedling from WT showing the SAM and the emerging leaf primordia. Note that the L4 (**E**), and L1 and L2 (**F**) leaf primordia are not visible on the picture. Scale bar = 200 µm. **G**) Growth phenotype of *Slccs52a2-1* seedling at 4 DPG. Scale bar = 2 mm. **H**) Dissected seedling from the *Slccs52a2-1* mutant at 4 DPG showing two SAMs and four leaf primordia. Scale bar = 200 µm. **I-J**) Examples of SAM of different size from two distinct *Slccs52a2-1* seedlings. Scale bar = 200 µm.

To determine at which developmental stage the meristem undergoes duplication, we dissected seeds to observe the structure of the SAM within the mature embryo. The SAM of *Slccs52a2-1* mutant embryos presented a pattern of cellular disorganization (**Figure 6A**). The size and shape of the cells were irregular compared to that in WT meristem, and the overall structure of the SAM was severely altered, as it did not produce the expected dome-shape structure like in WT, but a flattened one. Therefore, not only the meristem height was erased (**Figure 6B**), but its width was significantly decreased (**Figure 6C**), as the number of cells composing the L1 layer was reduced to almost one third (**Figure 6D**). As a consequence, the synchronization and bilateral symmetry of the embryo development, as witnessed by the calculation of a Cotyledon Asymmetry Index, was deeply modified in the SAM of the *Slccs52a2-1* mutant, compared to WT (**Figure 6E**). In the *Slccs52a2-1* mature embryo, the SAM did not present any sign of fasciation, which suggests that the shoot duplication occurs post-embryonically. Interestingly, the expression of *WUSCHEL* (*WUS*), the essential regulator of the stem cell identity and maintenance in the SAM (Laux et al. 1996; Schoof et al. 2000), was found almost doubled in the *Slccs52a2-1* mutant when compared to WT, as early as germination is initiated (**Figure 6E**), suggesting larger stem cell pool and organizing center (OC).

**Figure 6.**
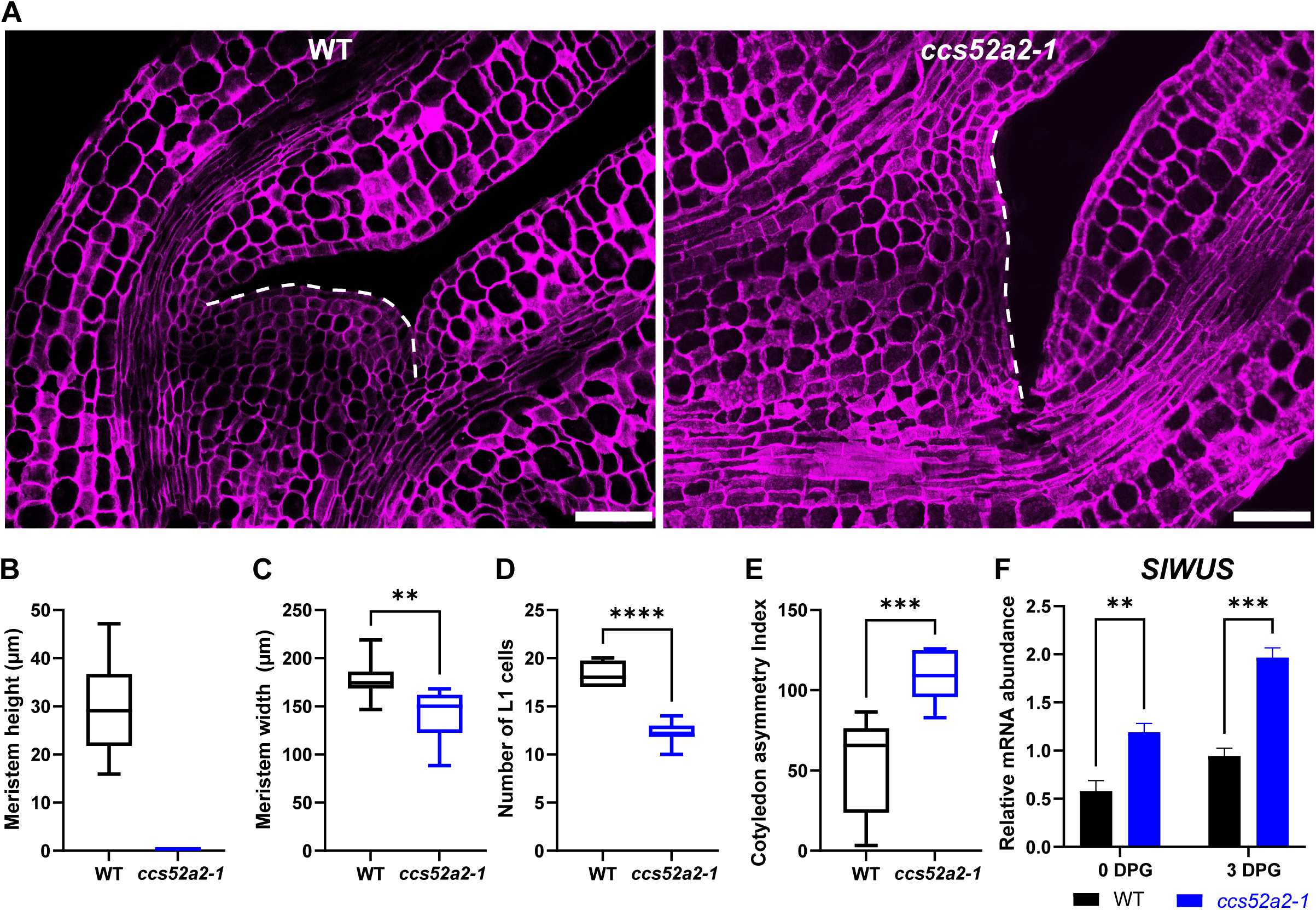
Phenotypic analyses of the shoot apical meristem in *Slccs52a2* mature embryo. **A**) Histological analysis of the *Slccs52a2* SAM compared to WT, following Calcofluorpropidium iodide staining. Scale bar = 50 µm. **B**) Determination of the meristem width. **C**) Determination of meristem height. **D**) Determination of the number of cells in the L1 layer. **E**) Determination of the Cotyledon Asymmetry Index, calculated as described in Materials and Methods. **F**) Expression analysis of *SlWUS* in dissected meristems by RT-qPCR. Statistical analysis was performed using Welch’s t-test (**B**, **D**, **E**) and ordinary two-way ANOVA followed by Šídák’s multiple-comparisons test, with a single pooled variance (F). *\*\*P* < 0.01; *\*\*\*P* < 0.001; *\*\*\*\*P* < 0.0001

Since root development in the *Slccs52a2-1* mutant was defective soon after seed germination (**Figure 5A; Supplemental Figure 8E**), we next investigated whether the RAM was also altered within the mature embryo. The structure of the RAM in the *Slccs52a2-1* mutant also displayed a disturbed cellular organization (**Supplemental Figure 8A**). The width of *Slccs52a2-1* roots was enlarged (**Supplemental Figure 8B**), as a result of a higher number of cortex cell layers (**Supplemental Figure 8C**). Finally, the expression of *WUSCHEL-RELATED HOMEOBOX 5* (*WOX5*), the *WUS* homologue in the root meristem (Sarkar et al. 2007), was found doubled in the *Slccs52a2-1* mutant when compared to WT (**Supplemental Figure 8D**).

Taken together these results thus suggest that SlCCS52A2 is involved in the regulation of meristem maintenance.

## Discussion

### The tomato genome encodes two functionally distinct CCS52A isoforms

In Arabidopsis, a recent evolutionary gene duplication occurred, giving rise to two CCS52A-type genes, namely *AtCCS52A1* and *AtCCS52A2* (Fülop et al. 2005). Such a gene duplication also occurred in tomato, as we here report the identification of *SlCCS52A2* alongside with its homolog *SlCCS52A1*. This gene duplication occurred as an independent event in each lineage, as it appeared after the Rosid-Asterid divergence, and resulted in a functional diversification conferring distinct functions in the regulation of endoreduplication and meristem maintenance as discussed below. Interestingly, a single *CCS52A* gene in rice plays an important role in plant development and plant architecture (Novais de Oliveira et al. 2022), as it harbors the dual function in endoreduplication and meristem maintenance that evolutionary diverged in both Arabidopsis and tomato. Not only OsCCS52A inhibits mitosis and induces endoreduplication (Su’Udi et al. 2012), but it also participates in the control of shoot branching and tillering in rice, via the APC/C^CCS52A^-dependent degradation of the transcription factor MONOCULM1 which regulates the initiation and outgrowth of axillary meristems (Lin et al 2012; Xu et al 2012).

In the present study, we investigated the functional *CCS52A* gene diversification in tomato. Similarly to Arabidopsis proteins, SlCCS52A1 and SlCCS52A2 display distinct tissue-specific expression patterns and loss-of-function phenotypes. However, marked differences between Arabidopsis and Tomato could be observed. When *SlCCS52A1* is knocked out, plant height is altered (**Figure 1A),** while the size and development of *Atccs52a1* mutant plants are similar to WT (Larson-Rabin et al. 2009; Baloban et al. 2013). Both *Atccs52a2-3* and *Slccs52a2* mutants display bifurcations of shoot apices (Liu et al. 2012; **Figure 1B**). However, the penetrance of this phenotype is quite different between the Arabidopsis and tomato mutants. While this phenotype was only reported for the *Atccs52a2-3* mutant where it occurred in only 12.8% of the plant shoot apices, 100% of *Slccs52a2* mutants displayed such a shoot duplication. In addition, the height of *Slccs52a2* mutant plants were not affected, as they displayed the same size than WT plants (**Figure 1B**), while *Atccs52a2* plants are severely stunted (Vanstraelen et al. 2009; Baloban et al. 2013).

### SlCCS52A1 inhibits cell division during tomato fruit development

The detailed cellular analyses of the *Slccs52a1* KO lines in the MicroTom background confirmed the inhibitory role of SlCCS52A1 on cell division. *Slccs52a1* mutations resulted in additional cell divisions resulting in an increased number of cell layers across the mesocarp, already slightly visible at anthesis and more prominent at 15 DPA (**Figure 3B**). So far, a limited number of APC/C^CCS52A1^ protein targets has been reported in plants (for a review see Willems and De Veylder, 2022). CCS52A1 mostly interacts with mitotic cyclins, thus having a direct action on cell cycle progression. Of major importance, was the discovery that CCS52A1 controls the stability of CYCA2;3, whose proteolytic degradation provokes the down-regulation of CDKB1;1 activity that is required to inhibit the onset of endoreduplication in Arabidopsis (Boudolf et al. 2009). Whether APC/C^CCS52A1^ also contributes to the control of endoreduplication during tomato fruit development via the selective degradation of SlCYCA2;3, still needs to be established.

So far undescribed phenotypes were observed when the SlCCS52A1 function is impaired. Indeed, the mesocarp of *Slccs52a1* fruits was characterized by the occurrence of unusual cell division planes witnessed by multiple additional cell walls within a cell (**Figure 4**), at developmental stages when no more cell divisions occur in the WT mesocarp tissue. These unusual cell division planes were seldomly observed in other regions of the pericarp, while the expression profile of *SlCCS52A1* was reported as uniform throughout the pericarp (with a light increase in collenchyma made of the three-to-four sub-epidermal cell layers) during fruit development (**Supplemental Figure 2D**). One explanation could be that the putative presence of unusual cell walls is much more difficult to observe in the smallest cells of the pericarp. As another explanation, only the most endopolyploid cells mainly present in the mesocarp (Bourdon et al. 2011; Tourdot et al. 2024) may undergo these aberrant divisions. Interestingly, a similar phenotype was reported for the tomato *Slgbp1* mutant, which displays untimely abnormal cell wall patterning within the mesocarp at late stages of fruit development (*i.e.* 20 DPA), and abnormal nuclei with decreased ploidy levels, thereby reducing cell sizes (Musseau et al. 2020). This mutation disrupts the *GUANYLATE BINDING PROTEIN1* gene (*SlGBP1)*, which encodes a large GTPase that belongs to the Dynamin Superfamily, known to control the expression of cell cycle genes (Fernandez-Lochu et al. 2025). In the *Slgbp1* mutant, the expression of *SlCSS52A1* is greatly reduced starting from 20 DPA (Musseau et al. 2020), while the expression of *SlDEL1* and *SlGTL1*, encoding direct repressors of *SlCCS52A1* (Breuer et al. 2012; Heyman et al. 2017), is increased, as well as the G2/M-specific *CDKB1* and *CYCB2;7*genes and the cytokinesis-specific *KNOLLE* gene. It is noteworthy that here we report the same behavior for these mitosis-associated regulatory genes when *SlCSS52A1* is disrupted (**Supplemental Figure 6**). Although SlGBP1 seems to act later than SlCCS52A1, it will be of interest to study the epistatic genetic interaction between these two genes, and the consequent involvement in the formation of the unusual cell walls. Whether this inhibition of cell division involves a remodeling of the cytoskeleton network, as suggested by the observed unusual cell wall patterning, remains to be deciphered. Nevertheless, it appears that both SlCSS52A1 and SlGBP1 play a crucial role in maintaining differentiated (endoreduplicated) cells in a non-proliferative status, thus acting as inhibitors of cell division during fruit development.

Another phenotype observed in the *Slccs52a1* mutant was the presence of abnormal nuclei displaying several nucleoli, instead of a single nucleolus (**Figure 4E**). In addition, the presence of spread-out 5S rDNA hybridization dot signals, instead of clustered dots, revealed that the multivalent sister chromatids forming polytenic chromosomes in endoreduplicated nuclei (Schubert et al. 2006; Bourdon et al. 2012) are probably no longer bundled together, suggesting a return of endoreduplicated nuclei towards a proliferative state, albeit with a failure to perform a complete mitosis. The onset of endoreduplication is generally considered as an ‘end step’ towards differentiation (Orr-Weaver, 2015), and only a few examples of re-entry into cell division have been reported. In mouse and human, it was reported that endoreduplicated cells can resume and complete a canonical cell cycle (Duncan et al. 2010; Leysi-Derilou et al. 2010). In *Drosophila* as well, a pre-anaphase mechanism was described to ensure a proper segregation of paired sister chromatids, thus allowing mitosis in endoreduplicated cells (Stormo and Fox, 2016). To our knowledge, the only two such examples of re-entry into mitosis reported in plants are the effects of the CDK-specific inhibitor ICK1/KRP1 overexpression in endoreduplicated trichome-neighboring cells of Arabidopsis leaves (Weinl et al. 2005) and that of a non-functional SlGBP1 in tomato fruit (Musseau et al. 2020).

### SlCCS52A2 regulates meristem maintenance

In Arabidopsis, AtCCS52A1 and AtCCS52A2 are both important for the onset of endoreduplication in leaf development (Baloban et al. 2013; Lammens et al. 2008; Larson-Rabin et al. 2009). During fruit development in tomato, SlCCS52A1 and SlCCS52A2 do not seem to share this function in regulating endoreduplication. First, the expression of *SlCCS52A2* is very low in developing fruit, suggesting a different mechanism of action (**Supplemental Figure 2C-E**). Second, unlike *Slccs52a1*, the decrease in fruit weight observed with the loss-of-function of *Slccs52a2* was not associated with a reduction in DNA ploidy levels (**Figure 2H**).

If a reduction in DNA endopolyploidy levels and thus in the associated cell size is not responsible for the decrease in fruit size in *Slccs52a2* mutants, then it must be cell division that does. In the *Slccs52a2* mutant lines, the thickness of the ovary and fruit pericarp at 30 DPA and the number of pericarp cell layers at 30 DPA were not affected (**Figures 2E and 2K**), which indicates a modification in cell division planes according to a medio-lateral axis to account for decreased fruit size. Indeed, while periclinal cell divisions occurred normally, anticlinal cell divisions were significantly decreased within the E1 epidermal cell layer of *Slccs52a2* mutant ovaries (**Figure 2L**), thus affecting the ovary diameter at anthesis (**Figure 2J**), and ultimately fruit size (**Figure 2B**). Therefore, SlCSS52A2 behaves quite differently from SlCCS52A1. While the latter inhibits cell division according to a fruit developmental (timely) pattern, SlCSS52A2 seems to regulate cell division according to a spatial pattern. This was also observed for AtCCS52A2 during root development, as it restricts cell divisions directly in the distal RAM, but not in the proximal meristem (Vanstraelen et al. 2009).

A functional analogy between AtCCS52A2 and SlCCS52A2 also appears to hold true regarding meristem maintenance. Alike its Arabidopsis counterpart, *SlCCS52A2* is strongly expressed in the SAM (**Supplemental Figure 2A**). When *SlCCS52A2* is knocked out, the SAM organization is deeply affected, as early as in the mature embryo (**Figure 6**), leading to the meristem fasciation and consequent shoot duplication as a post-embryonic event (**Figure 5**). In addition, we noticed a systematic doubling of *SlWUS* expression in dissected meristems from mature embryos and 3 DPG seedlings, which may be indicative of a larger OC then splitting into two as to form the meristem duplication. These observations thus showed that SlCCS52A2 is involved in the maintenance of QC and stem cell niche activities.

Despite the structural differences between Arabidopsis and tomato RAM, we also observed the same phenotypical alterations within the RAM when *SlCCS52A2* is disrupted: root growth was severely altered, witnessing deregulated cell divisions, and the cellular organization within the RAM was also defective (**Supplemental Figure 8**). There again, the expression of *SlWOX5* was strikingly enhanced in RAM from mature embryos and 3 DPG seedlings. Interestingly, these are common phenotypes obtained in Arabidopsis, with the knock-out of *AtCCS52A2* (Vanstraelen et al. 2009) or the AtCCS52A2 selective degradation via the SCF^FSB1^ E3 ubiquitin ligase (Geem et al. 2022). Impairing AtCCS52A2 function at the transcriptional or post-translational level, both gives rise to a larger QC region with enhanced *WOX5* activity, a high cell proliferation rate within the QC and a low mitotic activity of meristematic cells, ending up with a decreased root growth. In Arabidopsis, CCS52A2 mediates the spatial and temporal degradation of CYCA3;4, allowing the proper stem cell organization within meristems (Willems et al., 2020). In addition to direct cell cycle effectors, CCS52A2 interacts with the transcription factor ETHYLENE RESPONSE FACTOR115 (ERF115), which acts as a rate-limiting factor of QC cell proliferation (Heyman et al. 2013). By mediating the degradation of ERF115, CCS52A2 thus allows the maintenance of a low proliferation rate in the QC and proper stem cell niche organization.

Therefore in both SAM and RAM, SlCCS52A2 is involved in meristem maintenance to preserve the structural and cellular organization of both the QC and the stem cell niche, and consequently to ensure a normal rate of cell divisions required for proper plant architecture and development.

In conclusion, this work aimed at studying the functional diversification of the two *SlCCS52A* genes during tomato fruit development. First, we confirmed the role of SlCCS52A1 as a negative regulator of the cell cycle and highlighted an unraveled function in the control of endoreduplication during fruit growth, as SlCCS52A1 maintains endoreduplicated cells in a non-proliferative status. Second, the newly discovered *SlCCS52A2* is involved in meristem maintenance, sharing with *SlCCS52A1* a common function as a negative regulator of cell division. However, the distinct phenotypic outcomes observed upon the loss of function of *SlCCS52A* genes indicate different mechanisms that remain to be fully understood.

## Author contribution

J-P.M., C.C. and N.G. conceived the project and designed the research. J-P.M. and N.B. performed the research. All authors analyzed and discussed the results. J-P.M., C.C. and N.G. wrote the manuscript.

## Acknowledgements

We express our deepest thanks to Isabelle Atienza, Aurélie Honoré and Valérie Rouyère, for taking care of the plant culture in the greenhouse.

## Supplemental Data

**Supplemental Figure 1.** Comparison of the CCS52A protein sequences from Tomato (SICCS52A1 and SICCS52A2) and Arabidopsis (AtCCS52A1 and AtCCS52A2).

**Supplemental Figure 2.** Expression pattern of *SICCS52A1* and *SICCS52A2*.

**Supplemental Figure 3.** CRISPR/Cas9-induced mutations producing truncated versions of SlCCS52A1 and SlCCS52A2 proteins.

**Supplemental Figure 4.** Double shoot phenotype in *Slccs52a2-1*, used as a representative line.

**Supplemental Figure 5.** Phenotypical analysis of *Slcss52a1* mutants in the course of fruit development.

**Supplemental Figure 6.** Expression of cell division-related genes in *Slccs52a1*.

**Supplemental Figure 7.** Analysis of the source/sink relationship in the *Slccs52a2* fruit growth.

**Supplemental Figure 8.** Phenotypic analyses of root apical meristem in the *Slccs52a2* mutant.

**Supplemental Table 1. List of primers used in this study.**

## Data availability statement

The authors responsible for distribution of materials integral to the findings presented in this article in accordance with the policy described in the Instructions for Authors (https://academic.oup.com/plcell/pages/General-Instructions) are: Jean-Philippe Mauxion and Nathalie Gonzalez.

