## Supplemental figures for "The APC/C activators SlCCS52A1 and SlCCS52A2 regulate cell divisions during plant and fruit development via different mechanisms": Suppl Figures.pdf

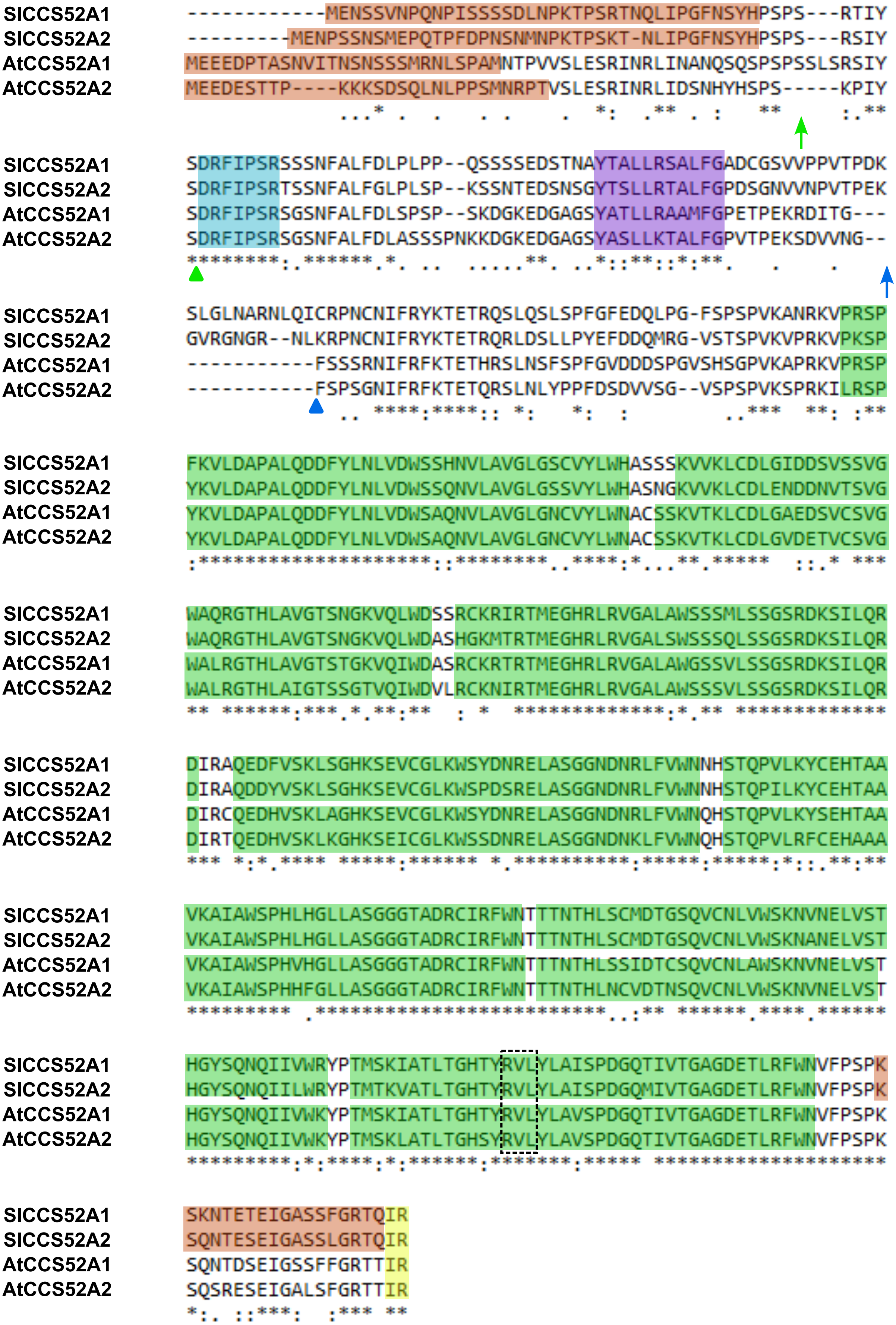


**Supplemental Figure 1**. Comparison of the CCS52A protein sequences from Tomato (SlCCS52A1 and SlCCS52A2) and Arabidopsis (AtCCS52A1 and AtCCS52A2).

Identical and conserved amino-acids are highlighted with an asterisk and a colon, respectively. The different protein domains are highlighted as follows: orange, disordered regions; blue, CDH1-C-box motif; purple, CDH1-CSM motif; green, WD repeat motifs; yellow, N-terminal IR residues. Together the C-box, the CSM and the IR residues allow the interaction with the APC/C. The conserved cyclin binding RVL motif is boxed in dotted lines. The position of the mutation obtained by the CRISPR-CAS9 gene editing approach is indicated by an arrow (blue for *Slccs52a1* and green for *Slccs52a2*), and the position of the premature stop by a triangle of the respective color.

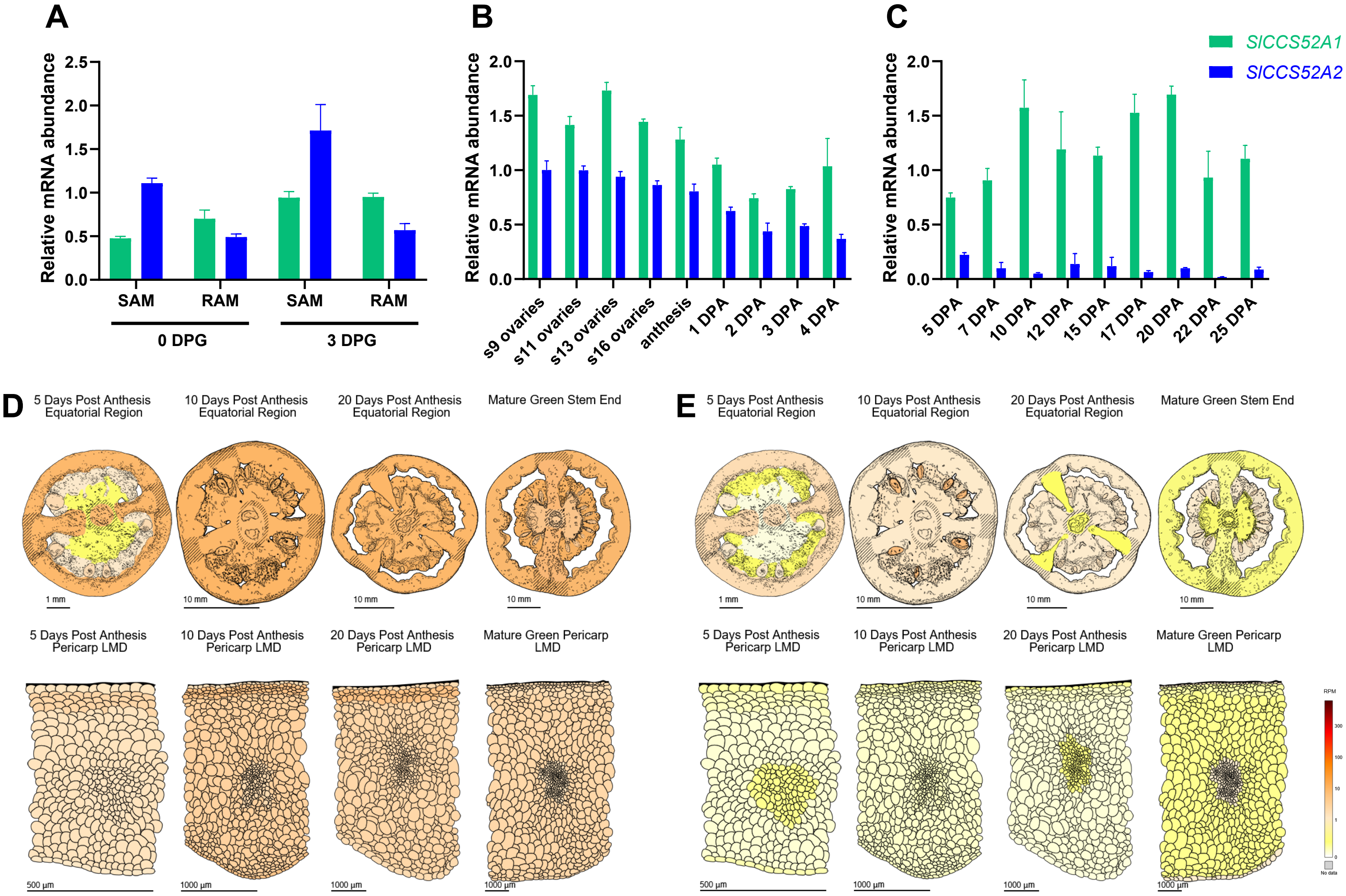


**Supplemental Figure 2.** Expression pattern of *SlCCS52A1* and *SlCCS52A2*.
**A**) Expression data for *SlCCS52A1* and *SlCCS52A2* in the SAM and RAM. **B**) Expression data of *SlCCS52A1* and *SlCCS52A2* in ovaries from developing floral buds and during very early fruit development in cv. MicroTom. **C**) Expression data of *SlCCS52A1* and *SlCCS52A2* in the course of fruit development. **D** and **E**) Expression data of *SlCCS52A1* (**D**) and *SlCCS52A2* (**E**) in fruit equatorial region and pericarp tissue, collected from the Tomato expression Atlas (http://tea.solgenomics.net) database. DPA, days post anthesis; DPG, days post germination; LMD: Laser MicroDissection.

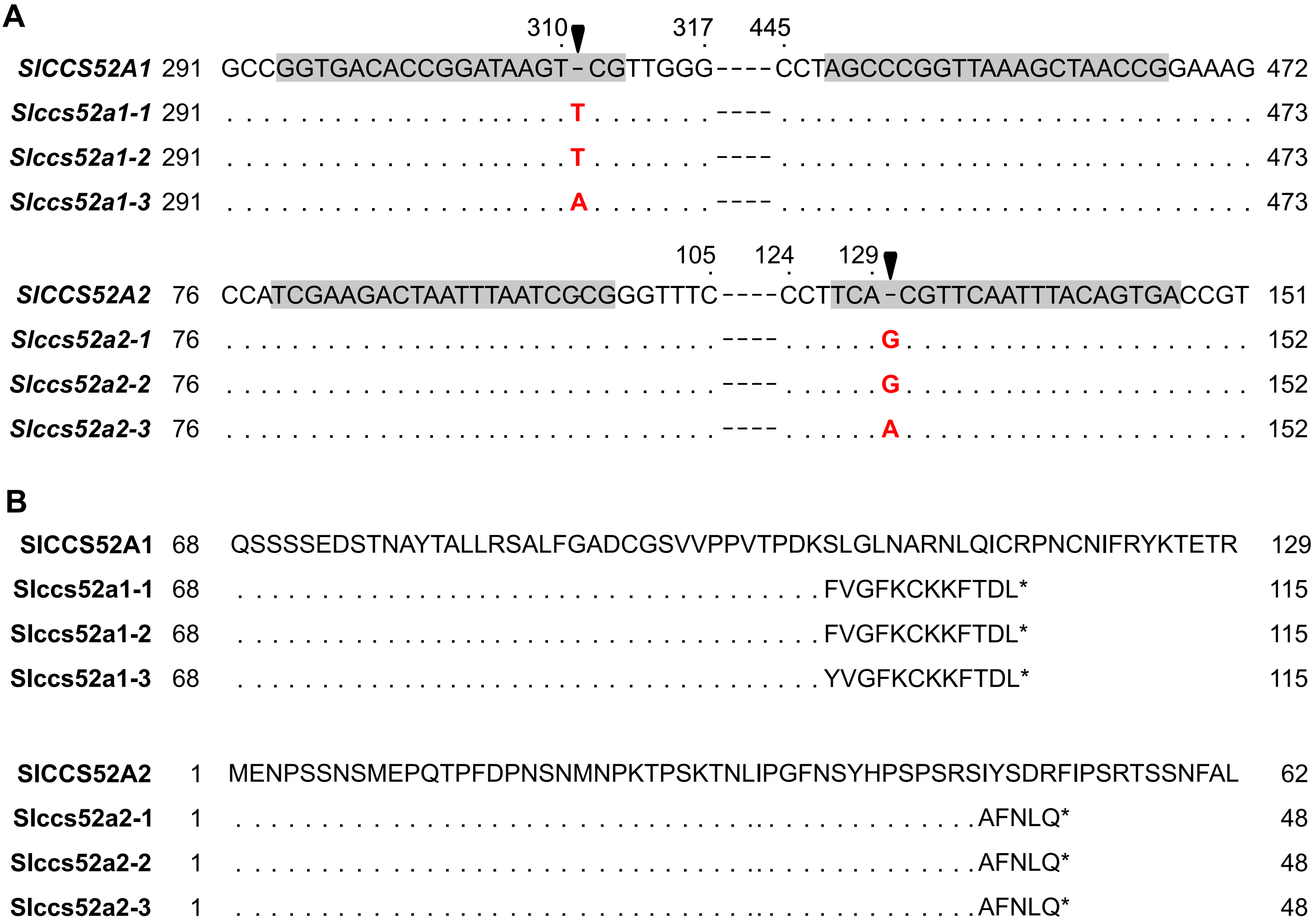



**Supplemental Figure 3.** CRISPR/Cas9-induced mutations producing truncated versions of SlCCS52A1 and SlCCS52A2 proteins. **A**) Localization of the induced mutations. Grey shading highlights sgRNA targets, and arrowheads indicate base insertions. **B**) Protein alignment of the primary protein sequences of SlCCS52A1 and SlCCS52A2, compared to the truncated proteins from the *Slcss52a1* and *Slccs52a2* lines, using ClustalW. All three *Slcss52a1* and *Slccs52a2* plants were homozygous for the mutation.

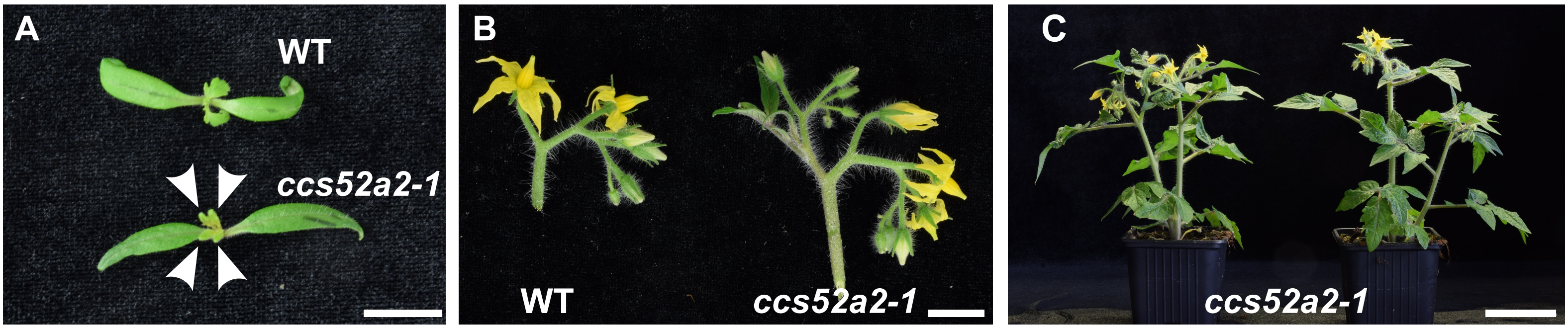


**Supplemental Figure 4.** Double shoot phenotype in *Slccs52a2-1*, used as a representative line. **A**) Phenotype of 10 days post-germination *Slcss52a2-1* seedlings, showing the emergence of two shoots after the full development of the cotyledons. Scale bar = 1 cm. **B**) Clustered inflorescence in a *Slcss52a2-1* plant compared to WT. Scale bar = 2 cm. **C**) Difference in shoot size between two *Slccs52a2-1* plants. Scale bar = 5 cm.

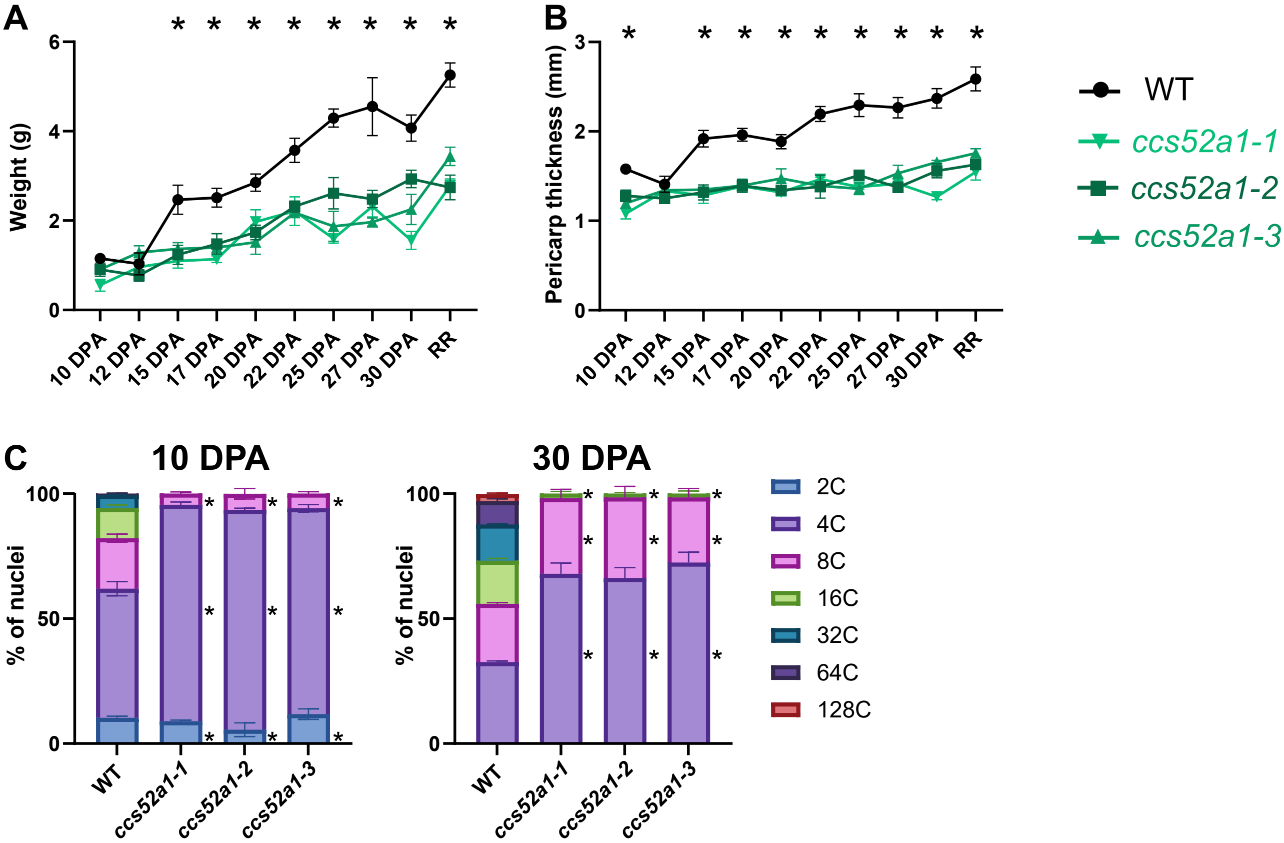



**Supplemental Figure 5.** Phenotypical analysis of *Slcss52a1* mutants in the course of fruit development. **A**) Evolution of fruit weight. **B**) Evolution of pericarp thickness. Asterisks represent significant difference compared to the WT at the same stage (**A** and **B**). RR: Red Ripe stage. *$P$ $<0.05$, ordinary two-way ANOVA and Dunnett’s multiple comparisons test, with individual variances. **C**) DNA ploidy levels in the *Slcss52a1* mutants compared to WT, at two developmental stages (10 and 30 DPA).

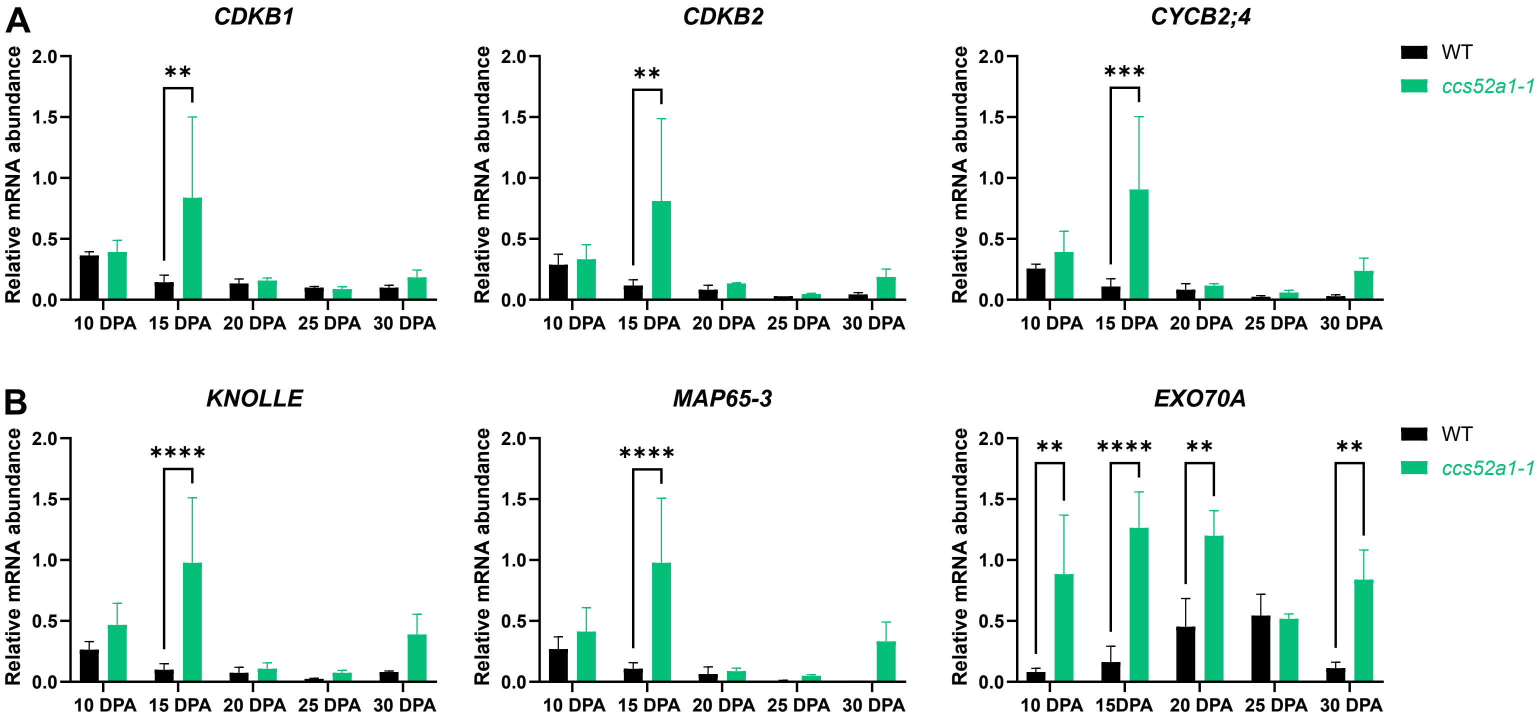


**Supplemental Figure 6.** Expression of cell division-related genes in *Slccs52a1* compared to WT. **A**) Genes encoding the cell cycle G2/M-phase specific proteins CDKB1, CDKB2 and CYCB2;4. **B**) Genes encoding the cytokinesis-associated proteins KNOLLE, MAP65-3 and EXO70A.

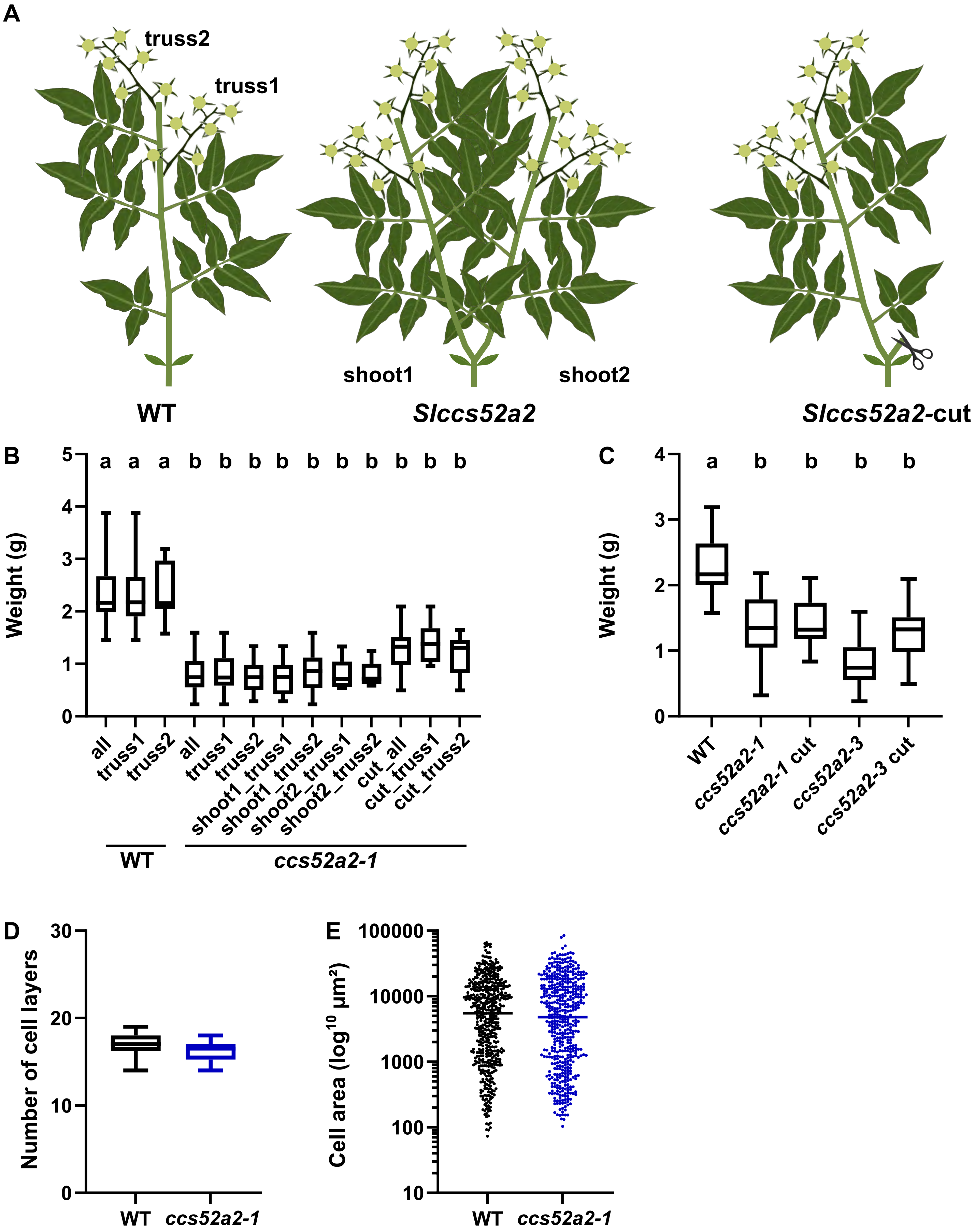


**Supplemental Figure 7.** Analysis of the source/sink relationship in the *Slccs52a2* fruit growth. **A**) Description of the experimental design used to compare *Slccs52a2* to WT. *Slcss52a2-cut*: *Slcss52a2* plants after removal of one of the two shoots. **B**) Comparison of fruit weight at 30DPA according to fruit positions on the plant. **C**) Determination of fruit weight at 30 DPA. **D**) Number of cell layers across the pericarp at 30 DPA. **E**) Cell size determination in the mesocarp tissue at 30 DPA. Statistical analysis was performed using one-way ANOVA with Tukey’s multiple range test (**B**) or Šídák's multiple comparisons test (**C**) adn Mann-Whitney test (**D**-**E**)

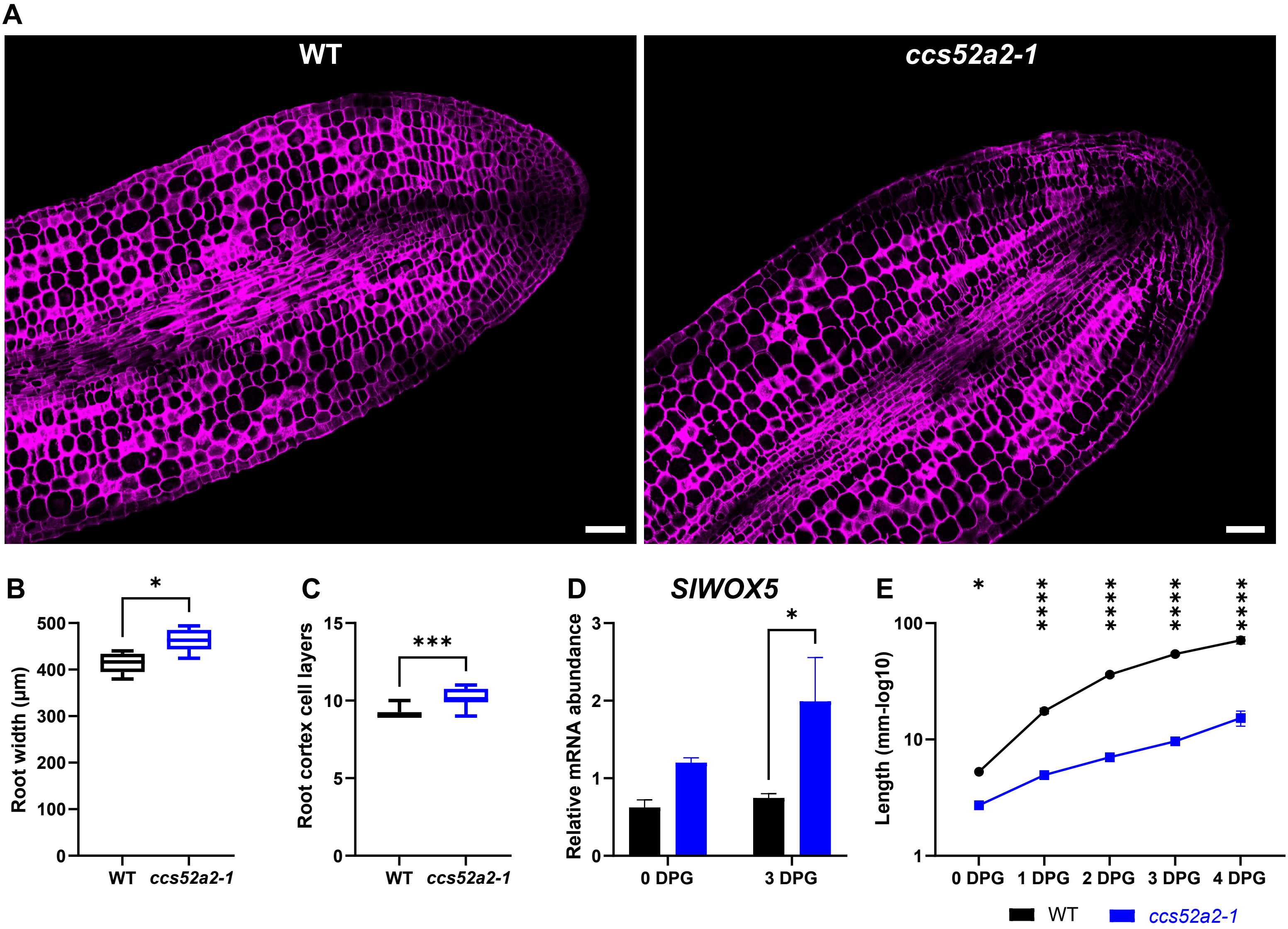


**Supplemental Figure 8**. Phenotypic analyses of the root apical meristem in the *Slccs52a2-1* mature embryo. **A**) Histological analysis of the *Slccs52a2-1* RAM compared to WT, following propidium iodide staining. The dotted line highlights the shape of the meristem dome. Scale bar = 50 µm. **B**) Determination of the meristem width. **C**) Determination of the number of cells in the root cortex. **D**) Expression analysis of *SlWOX5* by RT-qPCR. **E**) Determination of root growth post-germination. Statistical analysis was performed using Welch's t-test (**B**, **D**, **E**) and ordinary two-way ANOVA followed by Šídák’s multiple-comparisons test, with individual variances computed for each comparison (E). * $P < 0.05$ ; ***$P < 0.001$; ****$P < 0.0001$.

**Supplemental Table 1**. List of primers used in this study.

| | name | sequence |
| --- | --- | --- |
| FISH probes | 5S-rDNA-1 | GCACCGGATCCCATCAGAACTCC |
| | 5S-rDNA-2 | AGTTAAGCGTGCTTGGGCGAGAG |
| | 5S-rDNA-3 | GTGACCCCCTGGGAAGTCCTCGTG |
| qPCR | qSlNuDK-F | CGTGTACTGCTAATTGCTAATCC |
| | qSlNuDK-R | GAGCTTCAAGCCTTTCAAAGAG |
| | qSlMITOK-F | GCTTCAAAGAAGGGAGGTGAG |
| | qSlMITOK-R | GAAACTATCCTGCAGGTTTCC |
| | qtubulin-F | AACCTCTCGTGGATCACAGC |
| | qtubulin-R | GGCAGAAGCTGTCAGGTAACG |
| | qEif4a-F | GCTCCTCGATTACGACGTTG |
| | qEif4a-R | AGTGGACGATTTGGAAGGAAG |
| | KNOLLEqF | TGGTTGAGGCACAAGGAGAG |
| | KNOLLEqR | AAACTGGTGGCAATGGGGAT |
| | qCDKB1,1F | GTCTCACATATTCAGGTTGTTAGG |
| | qCDKB1,1R | CCATTGTGGATAAACATGCCAG |
| | qCDKB2,1F | AGGTACTCCTAATGAAGAACTCTG |
| | qCDKB2,1R | ATGCAACATCTCACTGAGAAGG |
| | qMAP65-3-1F | ACTGGTTGTACTTCTACTGCTG |
| | qMAP65-3-1R | TTTAAGCGTTCACTCTTCTCC |
| | qSlEXO70A1-2F | CCTACTCAGATAAGAACACATTCG |
| | qSlEXO70A1-2R | AACTTTCCAGATCCTCATGTG |
| | qCYCB2.4-F1 | CTGCTAACAAGATCCCTCCTG |
| | qCYCB2.4-R1 | GTGGCTTTGTTACCTCAACTG |
| | qWOX5-F2 | AAATTCATATGCCGAGACAGAG |
| | qWOX5-R2 | AACGTTGGATGATCCATTTCTG |
| | qSlWUS-F | TCTCCAGCAACTTACCCTTTTC |
| | qSlWUS-R | TCCAAATAGCTTGGCACATAC |
| | qCCS52A1-2F | TGGTCATAAATCAGAGGTTTGTGG |
| | qCCS52A1-2R | TATGCTCACAGTATTTCAGCACAG |
| | qCCS52A2-1F | AAGGTAGTGAAGTTGTGCGAC |
| | qCCS52A2-1R | GGCATCCCATAACTGAACTTTCC |
| CRISPR construct and sequencing | seq-CCS52A1-F | TACAGTGATCGTTTCATTCCGAG |
| | seq-CCS52A1-R | GCTAACACATTATGCGACGAC |
| | seq-CCS52A2-R | CGAAGGGAGTACCTTATAAGGC |
| | seq-CCS52A2-R2 | TGTCTTCCACAGATGCATACAG |
| | CCS52A1-g1 | tgtggtctcaATTGGTGACACCGGATAAGTCGTgtttaagagctatgctggaaaca |
| | CCS52A1-g2 | tgtggtctcaATTGCGGTTAGCTTTAACCGGGCTgtttaagagctatgctggaaaca |
| | CCS52A2-g1 | tgtggtctcaATTGTCAAAGACTAATTTAATCCCgtttaagagctatgctggaaaca |
| | CCS52A2-g2 | tgtggtctcaATTGTCACTGTAAATTGAACGTGAgtttaagagctatgctggaaaca |
